# A single pheromone causes interspecific mate discrimination in *Drosophila virilis*

**DOI:** 10.64898/2026.12.11.773080

**Authors:** Amisha Agarwala, Santiago R. Ramirez, Yasir H. Ahmed-Braimah

**Affiliations:** Department of Biology, Syracuse University, Syracuse, NY 13244; Center for Reproductive Evolution, Syracuse University, Syracuse, NY 13244; Department of Evolution and Ecology, University of California, Davis, CA 95616

**Keywords:** *Drosophila virilis*, behavioral isolation, cuticular hydrocarbons, (Z)-9-tricosene, chemosensation, speciation

## Abstract

Behavioral isolation is often the first reproductive barrier to arise between diverging populations, but the genes and sensory mechanisms behind both the signal and the preference are not well understood. Without both sides of the interaction, it is difficult to test how trait and preference loci stay coupled, or whether the signal diverges through sexual selection or as a byproduct of ecological adaptation. Insect cuticular hydrocarbons (CHCs) are an ideal system to investigate this problem because the same compounds can act as courtship contact pheromones and as protection against desiccation. Here we investigate behavioral isolation between *Drosophila virilis* and *D. novamexicana*, in which *D. virilis* males discriminate against *D. novamexicana* females. We confirm that male discrimination maps to the X chromosome and that female CHCs are the cue under discrimination. We show that *D. virilis* males detect the cue through foreleg tarsal chemoreceptors, and that (Z)-9-tricosene—a CHC that is abundant on *D. novamexicana* females but nearly absent from *D. virilis* females—is sufficient to induce dose-dependent discrimination against conspecific females. CRISPR knockouts of two candidate X-linked chemosensory genes expressed in the tarsi, *ppk23* and *CheA7a*, do not affect discrimination. In female oenocytes, expression divergence is concentrated in elongase and desaturase genes rather than core CHC biosynthesis genes. Finally, desiccation resistance tracks body color rather than species, indicating that CHC divergence likely did not strictly evolve as an adaptation for desiccation resistance. Together, these results identify the signal, the sensory organ and candidate biosynthetic changes underlying a behavioral barrier in the *D. virilis* group.

---

SPECIATION occurs when reproductive barriers evolve between diverging populations, such that gene flow between them is reduced or eliminated (Dobzhansky 1937; Mayr 1942). To understand speciation, particularly at the molecular level, it is necessary to understand the origin and mechanisms of these reproductive barriers. Prezygotic barriers prevent successful mating or fertilization. This includes behavioral isolation, where mating or courtship signals diverge between species and this mismatch leads to reduced mating between species. The importance of prezygotic isolation as the primary barrier to gene flow has long been debated in evolutionary biology. Traditionally, prezygotic isolation has been viewed as a byproduct of reinforcement — evolving upon secondary contact between divergent populations to prevent maladaptive hybridization (Dobzhansky 1940). Indeed, there is much evidence that prezygotic isolation can evolve due to reinforcement (Noor 1995; Hoskin *et al*. 2005; Nosil 2007; Matute 2010). However, evidence also suggests that prezygotic barriers are the first to establish in sympatry (Coyne and Orr 1997; Turissini *et al*. 2018) and recent studies suggest that they can evolve rapidly even in allopatry (Villa *et al*. 2019; Mahilkar *et al*. 2023), and therefore are an important primary barrier to gene flow.

Behavioral isolation can be multifaceted, and determining which traits are involved in mate recognition is often difficult due to the phenotypic complexity and context-dependence of multimodal courtship signaling systems. Similarly, the genetics underlying behavioral processes like mate choice have also generally been assumed to be complex (reviewed by Chenoweth and Blows 2006). The genetic architecture of behavioral isolation has been characterized through mapping studies, which reveal mixed results in terms of the number of genetic loci involved. In some studies, several genes are implicated (Shaw 1996; Ting *et al*. 2001; Yamamoto *et al*. 2024) but others find evidence for few or even single genes of large effect (Coyne *et al*. 1994; Doi *et al*. 2001; Ortíz-Barrientos and Noor 2005; Velthuis *et al*. 2005; Gould *et al*. 2010; Merrill *et al*. 2019; Xu and Shaw 2019b). This suggests that despite the often polygenic nature of behavior, the genetic changes that lead to mate discrimination as a reproductive barrier could be relatively simple (Arbuthnott 2009).

A key question in the evolution of behavioral isolation is the nature of the genetic coupling that prevents alleles under divergent selection and the components of assortative mating (or trait and preference) from being separated by recombination in the presence of gene flow. In a one-allele system, assortative mating results from the spread of the same allele in both populations, for example an allele that causes individuals to prefer mates that resemble themselves. Because no population-specific association has to be maintained, recombination cannot break it down (Felsenstein 1981; Ortíz-Barrientos and Noor 2005). In a two-allele system, by contrast, different alleles must become established in each population, such as alleles for a distinct signal and a matching preference. Recombination between these loci, and between them and loci under divergent selection, erodes the associations that maintain isolation, so coupling is likely to depend on physical linkage, inversions and pleiotropy. Many empirical studies have found physical linkage between the trait and preference loci (Wiley *et al*. 2012; McNiven and Moehring 2013; Blankers *et al*. 2019; Xu and Shaw 2019a). However, this evidence is not ubiquitous, and other studies have failed to find such linkage (Limousin *et al*. 2012; Hench *et al*. 2019; Unbehend *et al*. 2021). Inversions suppress recombination and lead to linkage, and have therefore been hypothesized to similarly facilitate speciation (Noor *et al*. 2001; Feder and Nosil 2009; Wellenreuther and Bernatchez 2018). Pleiotropic genes that determine both trait and preference are likely very uncommon (but see Vernier *et al*. 2023, though not in the context of assortative mating). However, pleiotropic genes that are subject to divergent selection and also lead to assortative mating have been found in multiple studies (Seehausen *et al*. 2008; Servedio *et al*. 2011; Merrill *et al*. 2012; Chung *et al*. 2014; Maan *et al*. 2017). We are limited in our examination of these processes as we often lack genetic data on both the traits and the corresponding preferences in cases of behavioral isolation.

Chemical signals and chemosensory systems are implicated in behavioral isolation across the metazoan tree of life (reviewed by Smadja and Butlin 2009). Molecules that organisms release, secrete, or carry on their bodies are used as chemical signals to communicate information to other individuals. Chemical signaling plays an important role in determining insect behaviors such as mating, foraging and establishing territory, by communicating identity, status, danger, or intent (Barbour *et al*. 2007; Lihoreau and Rivault 2009; Verheggen *et al*. 2010; Zhang *et al*. 2014; Couto *et al*. 2017; Chen *et al*. 2019; Vernier *et al*. 2019; Adams and Tsutsui 2020; Scarano *et al*. 2024). Cuticular hydrocarbons (CHCs) are a waxy layer of hydrocarbons (modified fatty acids) that cover the epicuticle and form a passive barrier that protects against desiccation and are produced in specialized cells called oenocytes, which line the interior dorsal abdominal cuticle (Billeter *et al*. 2009). In *Drosophila*, CHCs also function as chemical signals in a number of contexts, including as sex pheromones and mate recognition signals. The identity of pheromones that stimulate or inhibit mating have been identified in many cases (Antony *et al*. 1985; Billeter *et al*. 2009; Snellings *et al*. 2018; Khallaf *et al*. 2021).

*Drosophila* males perform contact chemosensation of nonvolatile pheromones (like CHCs) during courtship through receptors present on their proboscis and foreleg tarsi (Thistle *et al*. 2012) by licking or tapping the female abdomen (Hall 1994; Vedenina *et al*. 2013). The chemosensory genes and the neural networks involved in courtship and mating behaviors have been characterized across many studies (Bray and Amrein 2003; Ha and Smith 2006; Van Der Goes Van Naters and Carlson 2007; Lu *et al*. 2012; Fan *et al*. 2013; Fernández and Kravitz 2013; Lone *et al*. 2015; Vernier *et al*. 2023). However, the nature of changes at the genetic and mechanistic level of CHC perception that lead to the development of behavioral isolation are relatively unknown.

The *Drosophila virilis* subgroup consists of four closely related species: *D. virilis*, *D. lummei*, *D. americana* and *D. novamexicana*. *D. virilis* males mate with heterospecific females at far lower frequencies than conspecific females (Stalker 1942; Nickel and Civetta 2009; McNabney 2013). A QTL mapping study maps the male mate discrimination to the X chromosome, and behavioral observations show that *D. virilis* males terminate courtship after initial bouts (Nickel and Civetta 2009). The X chromosome also influences mating latency between *D. virilis* males and *D. americana* females — *D. virilis* males with a *virilis* X chromosome take longer to mate than those with an *americana* X chromosome. Experimental manipulation of the female CHC profile through perfuming-by-crowding has validated that this isolation is due to male mate discrimination, and that the basis of this choice is likely the CHC profile of the female. When heterospecific females are perfumed with *D. virilis* female CHCs, *D. virilis* males mate at frequencies comparable to conspecific matings (McNabney 2013). The genetic basis of the female component of isolation (CHC divergence), has been mapped using QTL mapping. For premating isolation between *D. virilis* and *D. novamexicana*, a single large-effect QTL was identified on the X chromosome (McNabney 2013). This QTL lies within a large inversion complex on the X chromosome, which precluded further fine mapping of the female component. Additional studies suggest that divergent CHC profiles due to mutations in the *elongase* gene lead to behavioral isolation where *D. americana* females discriminate against *D. novamexicana* males (Davis *et al*. 2021).

Here we investigate the behavioral isolation between *D. virilis* and *D. novamexicana* further by recapitulating key results, i.e., the genetic localization of the male discrimination to the X chromosome and the CHC profile as the female trait under discrimination. We also investigate the proximate mechanisms involved. We find that tarsal receptors are responsible for sensing the aversive hydrocarbon that triggers the mate discrimination, and identify the aversive CHC as (Z)-9-tricosene, which is a common pheromone in insects that is also known as “Muscalore”. We use transcriptomics to compare transcript abundance between the two species in male tarsi, focusing on X-linked chemosensory genes, and in female oenocytes, focusing on genes involved in CHC biosynthesis. We create knockout mutants of two chemosensory genes and show that they are not involved in mate discrimination. Finally, we show that the CHC differences do not contribute to any difference in desiccation resistance between the two species.

## Materials and Methods

### Fly Stocks

The *D. virilis* (15010-1051.49) and *D. novamexicana* (15010-1031.14) stocks used were maintained on a cornmeal-sucrose-yeast medium, at constant temperature (22°C) and a 12:12 hour light-dark cycle. For all crosses and experiments, virgin males and females were collected under light CO_2_ anesthesia within a day of eclosion and maintained in single-sex vials at a density of 25 flies per vial. Experiments and crosses were conducted on the 12th day post-eclosion unless stated otherwise. The *yellow D. virilis* mutant strain (15010-1051.18) and the *ebony D. novamexicana* strain (a gift from Patricia Wittkopp, U Mich.) used in the desiccation assay were also similarly maintained.

### Reciprocal F1 hybrids and perfuming-by-crowding experiment

F1 hybrid males were created through reciprocal crosses of *D. virilis* and *D. novamexicana. D. novamexicana* females were perfumed-by-crowding by combining 2 *D. novamexicana* females with 23 *D. virilis* females in a vial at the time of virgin collection. They were maintained together until the 12^th^ day post-eclosion, when the mating experiment was conducted.

For observed mating trials, individual males (*D. virilis*, *D. novamexicana* or an F1 hybrid male) and females (control or perfumed *D. novamexicana* females) were paired in fresh food vials by aspiration. The vials were placed on their side and observed for 3 hours and successful copulations was noted (n= 25 per male identity x female treatment pair; 6 replicates). All matings were conducted between 10 am and 2 pm.

Mating success was compared between groups using a binomial generalized linear model (GLM) with male identity, female treatment, and their interaction as fixed effects. The addition of replicate as a random factor results in a singular fit and was therefore omitted. Significance of the model terms was evaluated using analysis of deviance tables with Type III Wald *χ*^2^ tests (car v3.1.5, Fox and Weisberg 2019). Post hoc comparisons were performed using Tukey’s HSD (emmeans v2.0.4, Lenth and Piaskowski 2026).

### Tarsal amputation experiment

On the 12^th^ day post-eclosion, virgin *D. virilis* males were anesthetized with CO_2_ and their foreleg tarsi amputated using an X-Acto knife. (either the whole tarsus was removed, or just segments 2 through 5). Control *D. virilis* males (with tarsi left intact) were subjected to the same CO_2_ anesthesia without amputation. The males were then allowed to recover for 2 days. On the 14^th^ day post-eclosion, males were paired with *D. novamexicana* or *D. virilis* females for 24 hours in fresh food vials (n= 20 per male tarsal treatment x female identity pair; 6 replicates). The females were flash frozen in liquid N_2_ after 24 hours and stored at -20 °C until dissected.

The female reproductive tracts were dissected in 1x PBS and examined using dark-field and DIC microscopy (Olympus BX-50) for presence of sperm in the spermathecae, bursa and seminal receptacle. Sperm presence was scored without staining, as the sperm are readily visible within the reproductive tract under dark-field and DIC illumination.

Mating success was compared between groups using a binomial GLM with male tarsal treatment, female identity, and their interaction as fixed effects. The addition of replicate as a random factor results in a singular fit and was therefore omitted. Significance of the model terms was evaluated using analysis of deviance tables with Type III Wald *χ*^2^ tests (car v3.1.5, Fox and Weisberg 2019). Post hoc comparisons were performed using Fisher’s exact test, using the Benjamini-Hochberg method to adjust *p*-values for multiple comparisons (rstatix v1.1.0, Kassambara 2026).

### Foreleg tarsal RNA-Seq

Virgin *D. virilis* and *D. novamexicana* males were flash frozen using liquid N_2_ on the 12^th^ day post-eclosion and stored at -80 °C until dissected. Foreleg tarsi were removed using a sharp X-acto knife and transferred to ice-cold Schneider’s medium (ThermoFisher Scientific 21720024) (n=200 tarsi/replicate; 3 replicates/species). Samples were transferred to a Dounce tissue grinder and 500µL of TRIzol (ThermoFisher 15596026) was added before homogenizing the tissue. RNA was then extracted following the protocol described by Untergasser (2008) and the RNeasy Mini Kit (Qiagen 74106). The sequencing libraries were made using the NEBNext Single-Cell/Low Input RNA Library Prep Kit (NEB #E6420S).

Reads were trimmed using cutadapt v4.4.0 (Martin 2011) (settings --minimum-length 30 -q 20). HISAT2 v3.12.1 (Kim *et al*. 2019) was used to align trimmed reads for each species to their own reference genome (*D. virilis*, *D. novamexicana*). Transcript counts were obtained using featureCounts from subread v2.0.6 (Liao *et al*. 2014). Analysis on transcript abundances was performed in R 4.6.1 using the *edgeR* package (v4.4.0, Robinson *et al*. 2010; Chen *et al*. 2016, 2024). Only genes with more than 5 counts per million in at least 3 replicate samples across both species were included in further analysis. We fitted a quasi-likelihood negative binomial generalized log-linear model to the count data and then performed differential expression contrasts between the two species. Genes that were up or down regulated by *>* 4-fold and had FDR *<* 0.05 when compared between species were classified as significantly differentially expressed. The list of chemosensory genes in *Drosophila melanogaster* from Bontonou *et al*. (2024) was used to annotate chemosensory genes for this analysis. *D. virilis* and *D. novamexicana* orthologs of those chemosensory genes were determined using the DROSOMA database (Thiébaut *et al*. 2024) and the NCBI Orthologs database (Oh *et al*. 2025).

### Ka/Ks analysis

Ka/Ks ratios were calculated for X-linked chemosensory genes between *D. virilis* and *D. novamexicana*. We used the same list of chemosensory genes (Bontonou *et al*. 2024) and the same ortholog assignments (Thiébaut *et al*. 2024; Oh *et al*. 2025) as in the foreleg tarsal RNA-seq analysis. For each ortholog pair, the coding sequence for both species was retrieved from NCBI using the *rentrez* package (v1.2.4, Winter 2017). Coding sequences were aligned codon by codon with the *AlignTranslation* function in *DECIPHER* (v3.9.4, Wright 2024), which aligns the translated amino acid sequences and maps the alignment back onto the nucleotide sequences. Ka, Ks and Ka/Ks were then estimated from each pairwise alignment using the method of Li (1993), as implemented in MSA2dist (v.1.17.8, Ullrich 2026).

### Cuticular Hydrocarbon Profiles

12-day-old virgin *D. virilis*, *D. novamexicana* and F1 hybrid females were anesthetized with CO_2_ and placed in 2 mL glass vials (5 flies per vial, 6 replicates per genotype). In a second round of sampling, CHCs were also extracted from *D. novamexicana* females perfumed-by-crowding and from *D. virilis* females perfumed with 10, 50 or 100 µg of (Z)-9-tricosene (5 flies per vial, 5 replicates per treatment). Perfumed flies were prepared exactly as for the mating experiments (see *Reciprocal F1 hybrids and perfuming-by-crowding experiment* and *(Z)-9-tricosene perfuming*). 80µL of hexane (spiked with 10 ng/µL hexacosane as an internal standard) was immediately pipetted over them. The vials were placed on an orbital shaker on low shaking for 15 mins, followed by vortexing for 1 min. The extracts were then pipetted into fresh GC-MS vials (ThermoFisher Scientific 2-SVWKA8-CPK) and stored at -20 °C until analysis.

The cuticular hydrocarbon extracts were analyzed on an Agilent 7890B gas chromatograph fitted with a 30 m x 0.25 mm x 0.25 µm HP-5 Ultra Inert column and coupled to an Agilent 5977A mass spectrometer (Agilent Technologies). Helium was utilized as the carrier gas at a constant initial flow rate of 1.0 mL/min. 1 µL of the sample was introduced via an automated liquid sampler in split-less mode at a temperature of 250 °C, utilizing an Agilent 5190-2295 universal liner with a purge flow to split vent of 15 mL/min initiated at 0.75 min.

The GC oven temperature program was initiated at 40°C and held for 3.0 min. The temperature was then ramped at 10°C/min to 300°C, where it was held for 1.0 min, followed by a second ramp at 10°C/min to 315°C, for a final 1 min hold. The injector and transfer line temperature were maintained at 250°C. The mass spectrometer was operated in electron ionization mode at 70 eV. The ion source and quadrupole temperatures were maintained at 230°C and 150°C, respectively. Data acquisition was executed in full scan mode across the range of 50.00 to 550.00 m/z, with an analog-to-digital (A/D) sampling rate of 4, following an initial solvent delay of 4.00 min.

Chromatograms were analyzed in OpenChrom (Wenig and Odermatt 2010). A first-derivative threshold peak detection algorithm was applied to the total ion chromatograms (TIC), followed by identification of peaks through comparison with published chromatograms. Peaks were quantified through comparison with the internal standard (10 ng/µL hexacosane).

### (Z)-9-tricosene perfuming

The flies were perfumed with (Z)-9-tricosene using the methods described by Billeter *et al*. (2009). Briefly, 100 µL of (Z)-9-tricosene (Sigma-Aldrich 859885) solution (in hexane) was pipetted into 2 mL glass vials (Fisher Scientific 03-391-17). 4 different concentrations of (Z)-9-tricosene were used (0, 0.2, 1 and 2 µg/µL) to create glass vials with 0 (control), 10, 50 or 100 µg of (Z)-9-tricosene. The glass vials were left open in a fume hood overnight on an orbital shaker to allow the hexane to evaporate, leaving the (Z)-9-tricosene as a residue coating the inside of the perfuming vial. 5 virgin *D. virilis* females were aspirated into an empty 2 mL vial and then tapped into the perfuming vial. The flies were vortexed gently in the vials in 3 rounds of 10 seconds each, with 10 mins of rest in between. After the final round of vortexing, the flies were transferred to fresh food vials and allowed to rest for an hour. They were then aspirated into the mating observation vials, the *D. virilis* or *D. novamexicana* males were also inserted by aspiration and the pairs were observed for mating for 3 hours (n= 22-25 (per female (Z)-9-tricosene concentration x male identity pair) x 3 replicates). The female treatment identity was masked during observation. Matings were conducted between noon and 4 pm.

Mating success was compared between groups using a binomial generalized linear mixed model (GLMM) (lme4 v2.0.6, Bates *et al*. 2015) with male tarsal treatment, female identity, and the interaction as fixed effects. Replicate was included as a random effect. Significance of the model terms was evaluated using analysis of deviance tables with Type III Wald *χ*^2^ tests (car v3.1.5, Fox and Weisberg 2019). Post hoc comparisons were performed using Tukey’s HSD (emmeans v2.0.4, Lenth and Piaskowski 2026).

### CRISPR-Cas9 gene knockouts

For each of the two candidate genes analyzed here, two paired sgRNAs were designed for each gene using Geneious Prime (https://www.geneious.com), targeting the coding region of the gene. The sgRNAs were created following the protocol described by Bassett *et al*. (2013). The sgRNAs were injected into *D. virilis* embryos along with Cas 9 protein (NEB M0646). The G0 survivors were collected and mated to WT *D. virilis* flies. G1 siblings from each G0 fly were crossed to each other and the G1s were screened for successful deletion by PCR. Male offspring of heterozygous female G1s (WT/KO) were used for mating assays then screened to determine their genotype (WT or KO) by PCR.

Mating behavior was assayed by pairing WT and mutant *D. virilis* males with *D. virilis* and *D. novamexicana* females for 24 hours. Mating was scored by dissecting the female reproductive tract and checking for presence of sperm (as described in the tarsal amputation experiment). Mating success was compared between crosses (for a single gene) were performed using Fisher’s exact test, using the Benjamini-Hochberg method to adjust *p*-values for multiple comparisons (rstatix v1.1.0, Kassambara 2026).

### Oenocyte RNA-Seq

Virgin *D. virilis* and *D. novamexicana* females were flash frozen using liquid N_2_ on the 12^th^ day post-eclosion and stored at -80 °C until dissected. Flies were dissected in 1x PBS. The abdomen was severed from the thorax using an X-acto knife, and the abdomen was opened along the ventral side, to remove gut, heart and reproductive tissue using forceps. The dorsal abdomen was separated from the ventral abdomen, and forceps and a fine needle were used to remove as much fat body as possible while leaving oenocytes intact. The dorsal abdominal filet with oenocytes was transferred to ice-cold Schneider’s medium (ThermoFisher Scientific 21720024) (n=50 abdomen per sample, 3 samples per species) in a 1.5 mL microcentrifuge tube. 100 µL of TRIzol (ThermoFisher 15596026) was added before crushing the tissue with a micropestle. RNA was then extracted following the protocol described by Untergasser (2008) and the RNeasy Mini Kit (Qiagen 74106). rRNA depletion was performed using the NEBNext RNA Depletion kit (NEB #E7870) and cDNA and DNA libraries were created using the NEBNext Ultra II Directional RNA Library Prep Kit (NEB #E7760).

Reads were trimmed using cutadapt v4.4.0 (Martin 2011) (settings --minimum-length 30 -q 20). HISAT2 v3.12.1 (Kim *et al*. 2019) was used to align trimmed reads for each species to their own reference genome. Transcript abundance was counted using featureCounts from subread v2.0.6 (Liao *et al*. 2014). Analysis on transcript abundances was performed in R 4.6.1 using the *edgeR* package (v4.4.0, Robinson *et al*. 2010; Chen *et al*. 2016, 2024). Only genes with more than 5 counts per million in at least 3 replicate samples across both species were included in further analysis. We fitted a quasi-likelihood negative binomial generalized log-linear model to the count data and then performed differential expression contrasts between the two species. Genes that had FDR *<* 0.05 when compared between species were classified as significantly differentially expressed.

### Desiccation Resistance Assay

For this assay, we used WT *D. virilis*, WT *D. novamexicana*, and two mutant strains, a *yellow D. virilis* strain (y[1] mt[1]; mutant for *yellow* and *miniature*, giving a yellow body and miniature wings) and an *ebony D. novamexicana* strain (w^-^ eb^-^; mutant for *white* and *ebony*, giving white eyes and a dark body). First instar larvae were collected at a density of 70 larvae per vial in a synchronized collection to reduce variation in development time and adult body size. Desiccation resistance was assayed following the procedure described by Wittkopp *et al*. (2011). Briefly, 12-day-old virgin females were placed in empty fly vials (5 flies/vial, 15 vials/strain/treatment) with mesh caps and stored in a plastic container with a lid. For the desiccation treatment, 300g of blue-indicating silica gel desiccant was placed at the bottom of the container. For the control treatment, the container had wet paper towels at the bottom. Hygrometers were used to monitor the relative humidity level and temperature in both containers for the duration of the experiment. The flies were kept in 24 hour light. 14 hours after the start of the experiment (during which no flies die), the number of dead flies in each vial was scored every hour until all the flies in the desiccation treatment died (maximum of 33 hours). The experiment was repeated for a total of 3 replicates.

Survival curves were compared for the desiccation treatments between strains using a non-parametric log-rank test with strain as a fixed factor (survival v3.8.12, Therneau and Grambsch 2000). Pairwise comparisons were done with a log-rank test using the Benjamini-Hochberg method for p value adjustment for multiple comparisons (survminer v0.5.2, Kassambara *et al*. 2026).

### Statistical analysis

Unless stated otherwise, data analysis was performed using R 4.6.1 (R Core Team 2026). Data was formatted appropriately for analyses using the *tidyverse* package (v2.0.0, Wickham *et al*. 2019).

## Results

### F1 hybrid male mate discrimination is determined by X chromosome genotype

To independently validate the mapping of the male mate discrimination to the X chromosome, we created reciprocal F1 hybrid males between *D. virilis* and *D. novamexicana.* These F1 hybrids are heterozygous for all autosomes, but the identity of their sex chromosomes depends on which reciprocal cross they come from. We assayed the mating success of each type of F1 hybrid male with control *D. novamexicana* females over 3 hours. Pairwise contrasts were taken from a single model that also included perfumed females, described in the following section.

We found that F1 hybrid males with a *D. virilis* X chromosome mated with WT *D. novamexicana* females in 11.3% of pairs, compared to 56.67% for F1 males with *D. novamexicana* X chromosomes (Figure 1, Table S1; Tukey’s HSD: *p*_adj_ = 8.46 *×* 10^−13^). This confirms that the major-effect locus underlying male mate discrimination maps to the X chromosome as reported by Nickel and Civetta (2009).

### Male mate discrimination depends on the female CHC profile

Because CHCs are plastic and highly variable, we also repeated the perfuming-by-crowding assay of McNabney (2013) with our strains, pairing each type of male with either control or perfumed *D. novamexicana* females. The interaction between male identity and female treatment had a significant effect on mating success (Figure 1; Table S1; binomial GLM: *χ*^2^ = 129.51, df = 3, *p* = 6.900 *×* 10^−28^), indicating that the effect of male genotype on mating success depends on the female CHC profile.

Mate discrimination is rescued when *D. virilis* males are paired with *D. novamexicana* females that have been perfumed-by-crowding with *D. virilis* female CHCs. *D. virilis* males mated with perfumed *D. novamexicana* females at a rate of 36%, compared to 0.67% with control *D. novamexicana* females (Figure 1; Table S2; Tukey’s HSD: p_adj_ = 3.59 *×* 10^−4^). The difference between the mating success of the two F1 hybrids was lost when they were paired with perfumed *D. novamexicana* females. F1 hybrid males with a *D. virilis* X chromosome mated with perfumed *D. novamexicana* females in 55.33% of pairs, compared to 45.33% for F1 males with *D. novamexicana* X chromosomes (Figure 1; Table S2; Tukey’s HSD: p_adj_ = 0.668). This aligns with the findings of McNabney (2013), i.e., *D. virilis* male mate discrimination is based on the female cuticular hydrocarbon profile.

**Figure 1.**
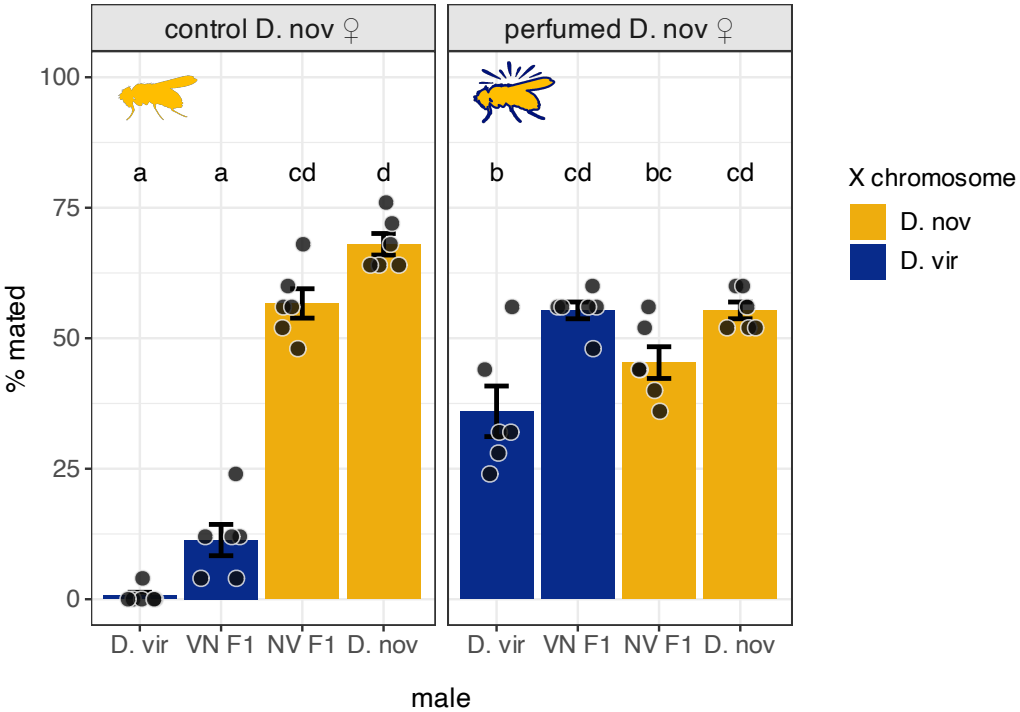
Mating frequencies of F1 hybrid males paired with control and perfumed-by-crowding *D. novamexicana* females for 3 hours. Male mate discrimination in F1 hybrids depends on X chromosome genotype and is rescued when *D. novamexicana* females are perfumed with *D. virilis* female CHCs. Bars are colored by the genotype of the X chromosome. Error bars show *±* SE. The male identity x female treatment interaction was significant (binomial GLM, *χ*^2^ = 129.51, df = 3, p = 6.900 *×* 10^−28^). Each point represents mating frequency in a single replicate (n=25). Crosses sharing a letter do not differ significantly (Tukey’s HSD, Benjamini-Hochberg p_adj_ *<* 0.05). VN F1 = F1 hybrid from a cross between *D. virilis* females and *D. novamexicana* males, NV F1 = F1 hybrid from a cross between *D. novamexicana* females and *D. virilis* males.

### Amputating the foreleg tarsi of D. virilis males rescues the mate discriminate against D. novamexicana females

Males use receptors on mouthparts and bristles on their foreleg tarsi to sense CHCs during courtship. We amputated the foreleg tarsi in *D. virilis* males to examine whether tarsal receptors are the responsible for mate discrimination. We examined the mating behavior of males with and without their foreleg tarsi with both *D. virilis* and *D. novamexicana* females over 24 hours.

The interaction of female identity and tarsal status has a significant effect on mating success (Figure 2; Table S3; binomial GLM: *χ*^2^ = 96.54, df = 2, p = 1.086 *×* 10^−21^). When the foreleg tarsi are amputated, the mate discrimination was rescued and *D. virilis* males mated with *D. virilis* (87.5%) and *D. novamexicana* females (70.83%) at comparable frequencies, though statistically different (Figure 2; Table S4; Fisher’s exact test: *p*_adj_ = 2.89 *×* 10^−03^). Similar results were seen when tarsal segments 2 through 5 were removed, while segment 1 was left intact; a mating rate of 90% with *D. virilis* females and 73.33% with *D. novamexicana* females (Figure 2; Table S4; Fisher’s exact test: p_adj_ = 1.82 *×* 10^−03^). These results indicate that receptors on the foreleg tarsi are used to sense the CHCs that cause male mate discrimination.

**Figure 2.**
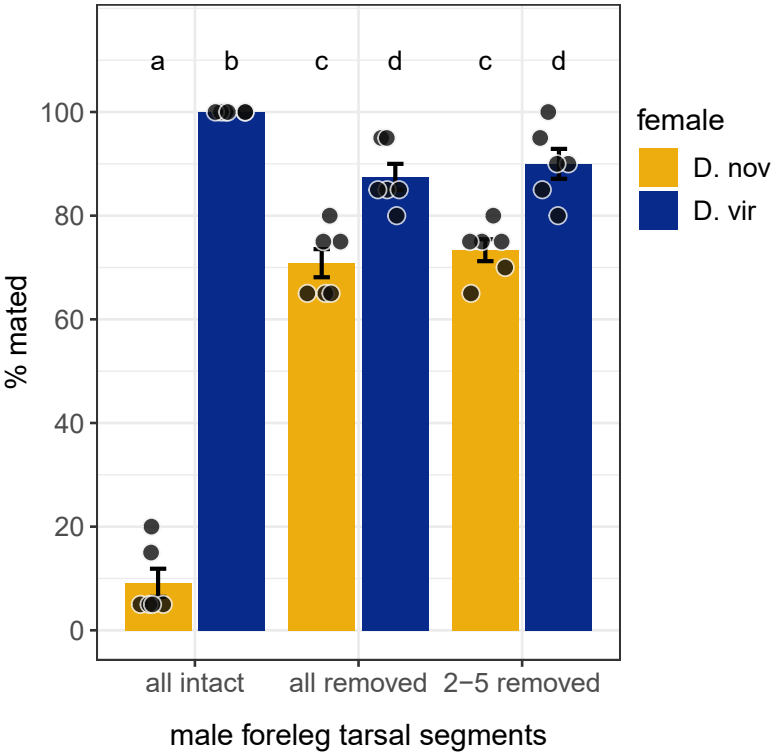
Mating frequencies of tarsi-amputated *D. virilis* males paired with *D. novamexicana* and *D. virilis* females for 24 hours. Male mate discrimination in *D. virilis* depends on foreleg tarsal receptors and is rescued when either the whole foreleg tarsi or tarsal segments Ka_KS2–5 are amputated. Bars are colored by female identity. Error bars show *±* SE. The female identity x tarsal treatment interaction was significant (binomial GLM: *χ*^2^ = 96.54, df = 2, p = 1.086 *×* 10^−21^). Each point represents mating frequency in a single replicate (n = 20). Groups sharing a letter do not differ significantly (Fisher’s exact test, Benjamini-Hochberg p_adj_ *<* 0.05).

### Ppk23 and CheA7a knockout does not affect mating success or mate discrimination

We performed RNA-Seq on *D. virilis* and *D. novamexicana* male foreleg tarsi to examine the differences in chemosensory gene expression. We find widespread differential expression of autosomal and X-linked chemosensory genes. 9 X-linked chemosensory genes (*CheA7a, ppk23, Ir21a, Ir7c, Ir7f, Obp8a, Obp19a, Obp19b, Obp19d)* are expressed in the tarsi, of which 4 are differentially expressed (*CheA7a, Ir7c, Ir7f, Obp19b*) between species (Figure 3).

**Figure 3.**
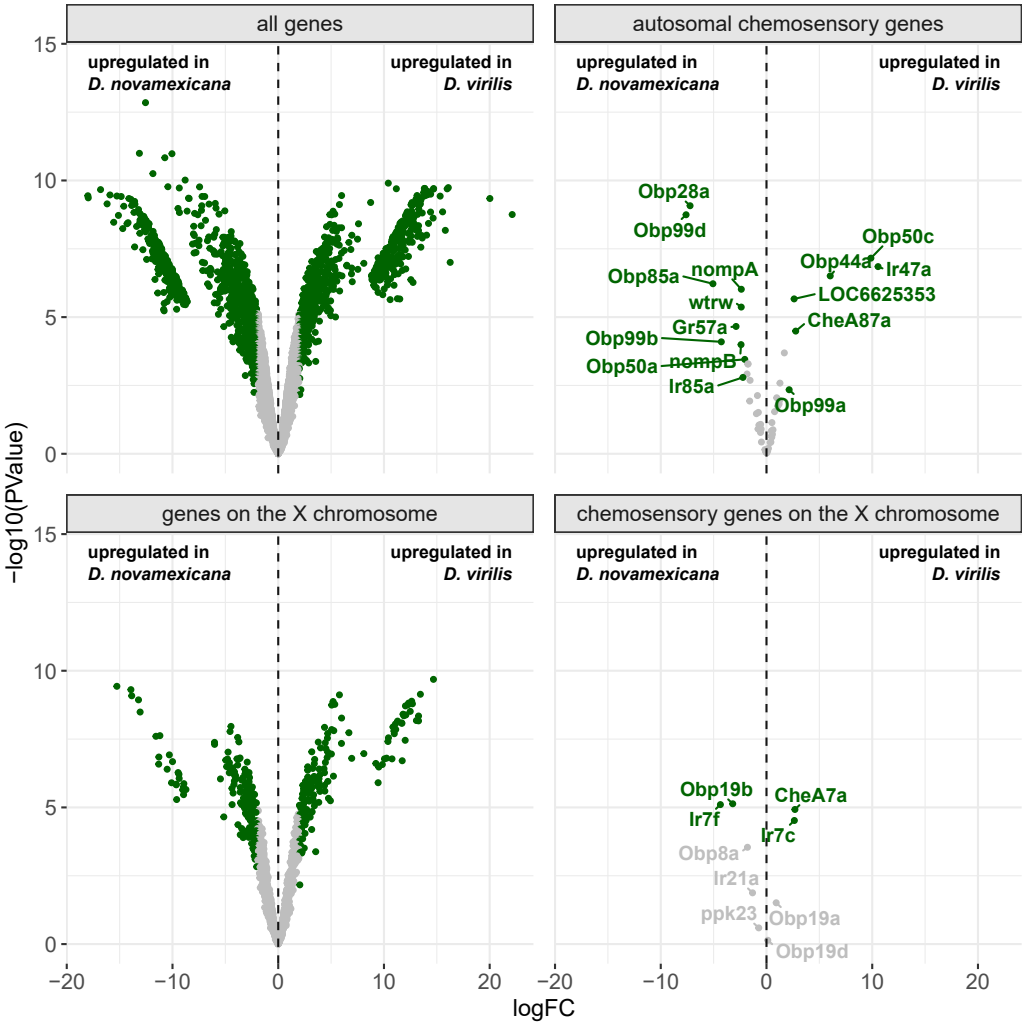
Volcano plots showing differential gene expression in foreleg tarsi between *D. virilis* and *D. novamexicana* males. A) All genes, B) chemosensory genes on autosomes, C) genes on the X chromosome, D) chemosensory genes on the X chromosome. Genes in green are significantly differentially expressed, and genes in grey are not. (|log_2_FC| *>* 2, FDR*>*0.05)

We created *D. virilis* knockout mutants for *ppk23* and *CheA7a*. *Ppk23* is a master regulator of courtship behavior and knockout has been shown to negatively affect courtship (Lu *et al*. 2012; Thistle *et al*. 2012; Toda *et al*. 2012). *CheA7a* is the most highly upregulated chemosensory gene in *D. virilis* tarsi compared to *D. novamexicana*. Additionally the ratio of nonsynonymous to synonymous substitutions is high (K_a_/K_s_ = 0.778; Table S5) between the two orthologs, and the *D. novamexicana* ortholog has a deletion of the N’ terminus signal peptide region compared to *D. virilis* — indicating the potential for significant functional changes between the species.

We tested the mating behavior of *ppk23* and *CheA7a* KO *D. virilis* males with both *D. novamexicana* and *D. virilis* females. Males and females were paired for 24 hours and mating was assessed by dissecting female reproductive tracts and checking for the presence of sperm. Neither knockout had a effect on mating success for *D. virilis* males with conspecific females or heterospecific *D. novamexicana* females (Figure 4, Table S6)

**Figure 4.**
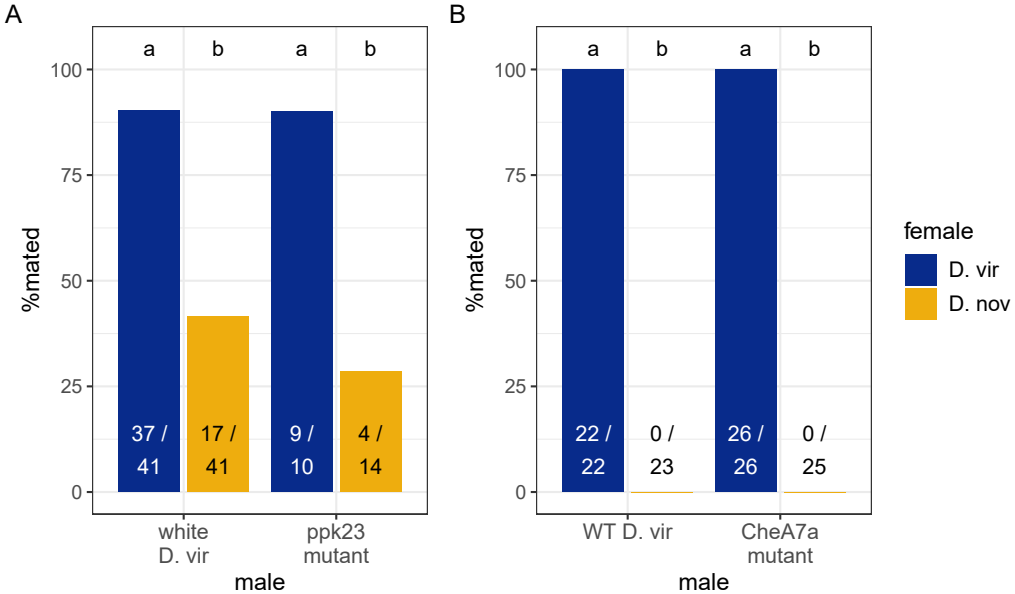
Mating frequencies of *D. virilis* A) *ppk23* and B) *CheA7a* knockout males paired with *D. virilis* and *D. novamexicana* females for 24 hours. Neither *ppk23* KO nor *CheA7a* KO affects the mate discrimination phenotype or mating success after 24 hours. The ratios within each bar show the ratio of mated pairs to the total pairs. Treatments connected by the same letter are not significantly different (*α* = 0.05) as determined by post hoc testing using pairwise Fisher’s exact test, with a Benjamini-Hochberg correction. Comparisons were made between crosses within each gene, and letters should not be used to compare across the two different mutants.

### Perfuming with (Z)-9-tricosene induces D. virilis males to discriminate against conspecific females

We performed GC-MS analysis to examine the difference in the CHC profile between females of the two species. A comparison of the chromatograms revealed that a 23-carbon compound—most likely (Z)-9-tricosene—is highly abundant in *D. novamexicana* females (mean *±* SD = 375.58 *±* 92.83 ng/fly) but is virtually absent in *D. virilis* females (5.11 *±* 2.43 ng/fly) (Figure 5; Welch’s two sample t-test: t = 9.77, df=5.02, p value =1.90 *×* 10^−4^). The analysis also shows that F1 hybrid females (from a cross between *D. virilis* females and *D. novamexicana* males) have low levels of (Z)-9-tricosene (18.24 *±* 5.68 ng/fly), consistent with the finding of McNabney (2013) that *D. virilis* males do not show mate discrimination against F1 hybrid females. The *D. novamexicana* females perfumed by crowding show similarly low levels of (Z)-9-tricosene (18.77 *±* 16.96 ng/fly), indicating that crowding substantially dilutes levels of the aversive CHC.

**Figure 5.**
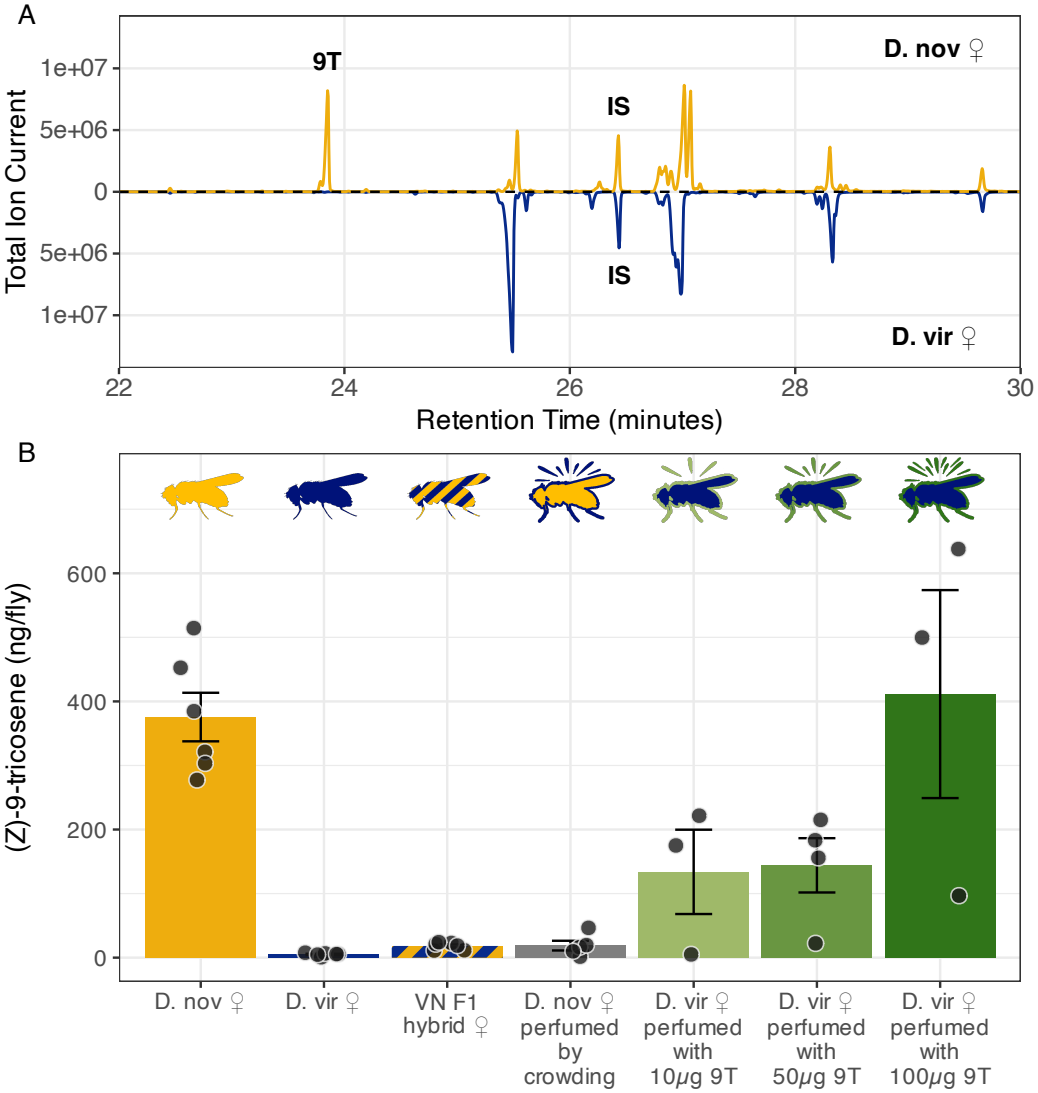
A) Representative GC-MS chromatograms of cuticular CHCs of *D. novamexicana* (top, yellow) and *D. virilis* (bottom, blue) females and B) Abundance of (Z)-9-tricosene in *D. virilis, D. novamexicana*, F1 hybrid and perfumed female cuticular hydrocarbon profiles (in ng/fly). A) IS marks the peak for the internal standard (hexacosane) used to calculate the absolute amounts of compounds in the profiles. 9T marks the peak for (Z)-9-tricosene. *D. virilis* females lack (Z)-9-tricosene in their CHC profiles. B) The abundance of Z-9-tricosene in the CHC profiles of *D. novamexicana*, *D. virilis*, F1 hybrid and females perfumed-by-crowding or perfumed with (Z)-9-tricosene Each point reflects a single replicate (n=5 pooled) of the CHC extract.

To directly test the effect of (Z)-9-tricosene on mate discrimination, we used several concentrations of a commercially available version of the compound to artificially perfume *D. virilis* females and paired them with either *D. virilis* or *D. novamexicana* males and examined mating success over 3 hours. The interaction between male identity and female perfuming concentration has a significant effect on mating success (Figure 6; Table S6; binomial GLMM: *χ*^2^ = 42.77, df = 3, p = 2.75 *×* 10^−09^). *D. virilis* males mated with *D. virilis* females perfumed with 100 µg (28% pairs mated) or 50 µg (56% pairs mated) of (Z)-9-tricosene at lower rates than with *D. virilis* females perfumed with of 10 µg (Z)-9-tricosene (96% pairs mated) or control *D. virilis* females (92% pairs mated) (Figure 6; Table S8). However, *D. novamexicana* males did not show a change in mating frequencies with *D. virilis* females at any concentration of (Z)-9-tricosene. This dose-dependent reduction in mating success restricted to *D. virilis* males is consistent with what would be expected for the aversive hydrocarbon that causes male mate discrimination.

**Figure 6.**
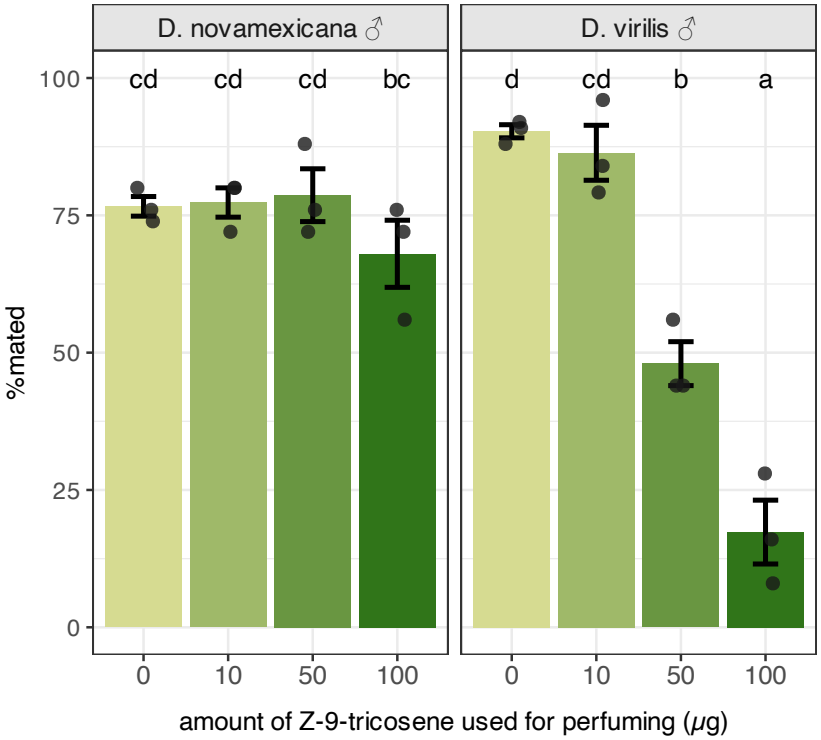
Mating frequencies of *D. virilis* and *D. novamexicana* males paired with *D. virilis* females perfumed with (Z)-9-tricosene over 3 hours. (Z)-9-tricosene perfuming induces mate discrimination by *D. virilis* males against *D. virilis* females in a dose-dependent manner (right panel) but has no effect on *D. novamexicana* males (left panel). Bars are colored by the dose of (Z)-9-tricosene used (0, 10, 50 or 100 µg). Error bars show *±* SE. The male identity x (Z)-9-tricosene dose interaction was significant (binomial GLMM: *χ*^2^ = 42.77, df = 3, p = 2.75 *×* 10^−9^). Each point represents mating frequency in a single replicate (n = 22–25). Treatments sharing a letter do not differ significantly (Tukey’s HSD: p_adj_ *<* 0.05).

GC-MS analysis reveals that both the 10 µg and 50 µg perfuming treatment result in moderate levels of (Z)-9-tricosene—10µg: 133.91 *±* 114.02 ng/fly; 50µg: 144.10 *±*84.76 ng/fly—being transferred to *D. virilis* females (Figure 5B). However, the 100 µg treatment results in levels closer to the average levels found natively in *D. novamexicana* females (411.43 *±* 281.18 ng/fly).

### Divergence in the CHC pathway is restricted to its specificity-determining steps

Differential expression analysis of female oenocytes revealed 1,642 genes that were differentially expressed between *D. virilis* and *D. novamexicana* (FDR *<* 0.05). To interpret these against prior knowledge of CHC biosynthesis, we compiled from the literature a list of 111 candidate genes with published roles in insect CHC biosynthesis, transport, regulation or perception (Table S9). Sixty-nine *D. melanogaster* genes were represented by 71 *D. virilis* orthologs, of which 17 (23.9%) were differentially expressed. *Cyp4g1*, the oxidative decarbonylase that converts every very-long-chain aldehyde into a hydrocarbon, was the most highly expressed gene in the entire dataset (logCPM 15.24) and showed no difference between species (log2FC 0.07, FDR *>* 0.99). The same was true of the elongation-cycle dehydratase *Hacd1* (log2FC -0.13), the oenocyte nuclear receptor *Hnf4* (log2FC +0.22), which directs the lipid-metabolic programme supplying the pathway (Storelli *et al*. 2019), the oenocyte-named reductase *FarO* (-0.64), *Cyp4g15* (-0.83) and the elongation-cycle ketoacyl reductase *spidey* (-1.05, FDR 0.57). The two species thus do not differ substantially in their capacity to make hydrocarbons and the differences appear likely compositional.

### An elongase gene shows a binary expression difference between species

Of nine elongases in the tested set, four were significantly differentially expressed with a large, bidirectional difference (Figure 7, S1). The strongest was *LOC6630978*, which is a very-long-chain fatty acid elongase and orthologous to *D. melanogaster CG31523*, which was expressed at high abundance in *D. virilis* oenocytes (logCPM 8.91) and essentially absent from *D. novamexicana* (log2FC +19.33, FDR 6.7 *×* 10^−6^). The same pattern is observed for *LOC6626909* (*CG17821*), where it was up 4.21 log2FC in *D. virilis* while its paralogue *LOC6626910* was unchanged. Two further elongases are differentially abundant in the opposite direction: *Elovl7* (-4.73, FDR 3.0 *×* 10^−5^) and *bond* (-5.03, FDR 3.0 *×* 10^−4^), with *Baldspot* up modestly (+1.60). *bond* is of particular interest because in *D. melanogaster* it is specifically required for the synthesis of the 23-carbon monoene 7-tricosene (Ng *et al*. 2015), the same chain length as (Z)-9-tricosene.

**Figure 7.**
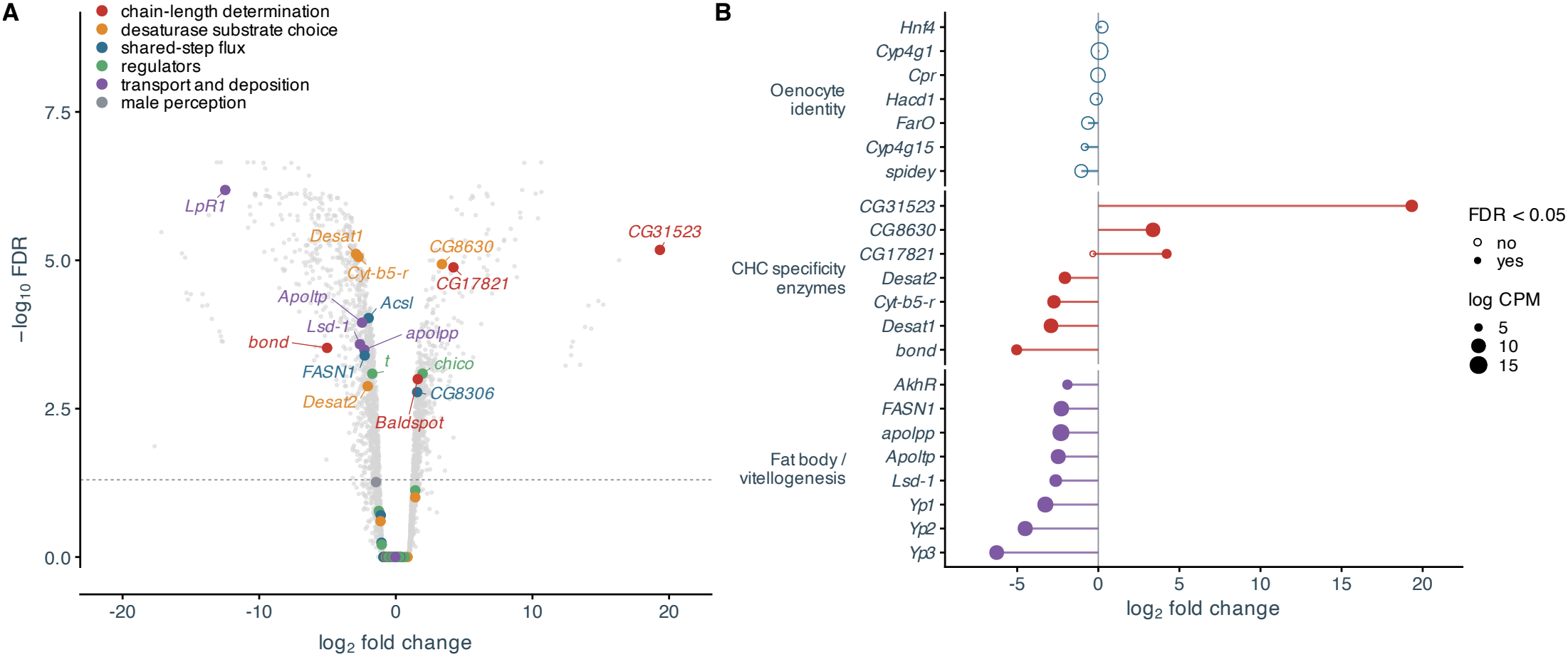
A. CHC-pathway divergence between *D. virilis* and *D. novamexicana* female oenocytes is restricted to specificity-determining steps. Volcano plot of all 7,889 tested genes (grey) with the 71 *D. virilis* loci matching the CHC candidate list overlaid and colored by pathway tier. Positive log2 fold change indicates higher expression in *D. virilis*. The dashed line marks FDR = 0.05. Significant candidate genes are labeled with their *D. melanogaster* ortholog. B. Oenocyte content is matched between species while fat-body-associated transcripts are not. Log2 fold change for three marker panels: oenocyte identity genes (blue), CHC specificity enzymes (red) and fat-body/vitellogenic transcripts (purple). Filled circles are significant at FDR *<* 0.05, open circles are not; point size is mean expression (logCPM). The uniform reduction of the fat-body panel in *D. virilis*, against a flat oenocyte panel, indicates a difference in adhering tissue or reproductive state and identifies which candidate list hits should be treated as provisional.

### A reciprocal shift in desaturase abundance between species

Four of ten tested desaturase-family genes were differentially expressed, and all four were abundantly expressed (Figure 7). *Desat1* (log2FC -2.92, logCPM 11.95, FDR 7.8 *×* 10^−6^) and *Desat2* (log2FC -2.06, logCPM 8.87, FDR 1.3 *×* 10^−3^), the two acyl-CoA delta-9 desaturases with established roles in *Drosophila* pheromone synthesis (Dallerac *et al*. 2000; Marcillac and Ferveur 2004; Ueyama *et al*. 2005), were both approximately four-fold lower in *D. virilis*, as was *Cyt-b5-r* (log2FC -2.73, FDR 8.8 *×* 10^−6^), the cytochrome b5 reductase that is upstream of deasturase functions. In addition, *LOC6632424*, an acyl-CoA delta-12 desaturase orthologous to *CG8630*, was approximately tenfold higher in *D. virilis* (log2FC +3.37, logCPM 11.85, FDR 1.2 *×* 10^−5^). Three further desaturases, including the delta-9 enzyme LOC6632429 (*CG15531*), were unchanged. Outside the desaturases, three fatty acyl-CoA reductases, members of a family that evolves by birth and death with lineage-specific expansions (Finet *et al*. 2019), differed, two *waterproof*-like enzymes being lower in *D. virilis* (LOC6625225, log2FC -5.35; LOC6629265, log2FC -3.17) and the *CG8306* orthologue higher (log2FC +1.56), while among the three fatty acid synthases only *FASN1* was significantly different between species (log2FC -2.28); the oenocyte methyl-branch synthase *FASN2* and *FASN3* were unchanged.

### The X chromosome is not enriched for oenocyte expression divergence

Because the genetic factors underlying male discrimination and female trait in this species pair localize to the X, we tested whether X-linked genes were disproportionately divergent in the female oenocyte transcriptome. Of 1,368 genes on the *D. virilis* X, 245 (17.9%) were differentially expressed, compared with 1,309 of 6,382 autosomal genes (20.5%; Fisher’s exact test, odds ratio 0.85, p = 0.031). Among genes on the candidate list, *tan* was the only X-linked member reaching significance (log2FC -1.73, logCPM 4.99, FDR 8.2 *×* 10^−4^). Its pathway partner *ebony*, which acts antagonistically on the same N-beta-alanyl dopamine pool and has been shown to affect both pigmentation divergence and CHC composition between *D. americana* and *D. novamexicana* (Lamb *et al*. 2020; Massey *et al*. 2019), was changed in the opposite direction and fell just outside the threshold (+1.43, FDR 0.075). Every other X-linked candidate identified from the literature was unchanged, including *Cyp4g1*, *Cyp4g15*, *FarO*, *spidey*, *Lsd-2*, *Met*, *usp* and *gce*. These results indicate that the previous genetic mapping of the female trait (i.e., the CHC difference) is a likely a trans-acting regulatory factor that alters CHC biosynthesis transcript abundance.

### Desiccation stress resistance is determined by body color (instead of species-specific CHC profiles)

One of the major functions of CHCs is to protect against desiccation (Gibbs 1998; Qiu *et al*. 2012; Chung and Carroll 2015; Nayal *et al*. 2024). We assayed desiccation resistance for *D. novamexicana* and *D. virilis* females to examine whether the observed changes in CHC profiles correlate with a change in desiccation stress resistance. *D. novamexicana* and *D. virilis* have markedly different body colors, with *D. virilis* being darker and *D. novamexicana* being lighter. We therefore used two additional strains in this assay — a lighter *yellow D. virilis* strain and a darker *ebony D. novamexicana* strain — to separate the effect of CHC profiles from the effect of body color on desiccation resistance (Figure S2). We find a significant effect of strain on desiccation resistance (Figure 8, S3; log-rank test: *χ*^2^ = 322, df = 3, p = 2.200 *×* 10^−69^). However, body color seems to be the major determinant of desiccation resistance, not species specific CHC profiles. *Ebony D. novamexicana* and WT *D. virilis* did not show a difference in survival (pairwise log-rank test: p_adj_ = 0.23) and *yellow D. virilis* and WT *D. novamexicana* were similar in their pattern of survival as well (pairwise log-rank test: p_adj_ = 0.97) (Figure 8). All other pairwise comparisons were significant (p_adj_ *<* 2 *×* 10^−16^). Together, this data suggests that the changes in the CHC profiles between the two species may not have evolved due to selection for desiccation resistance.

**Figure 8.**
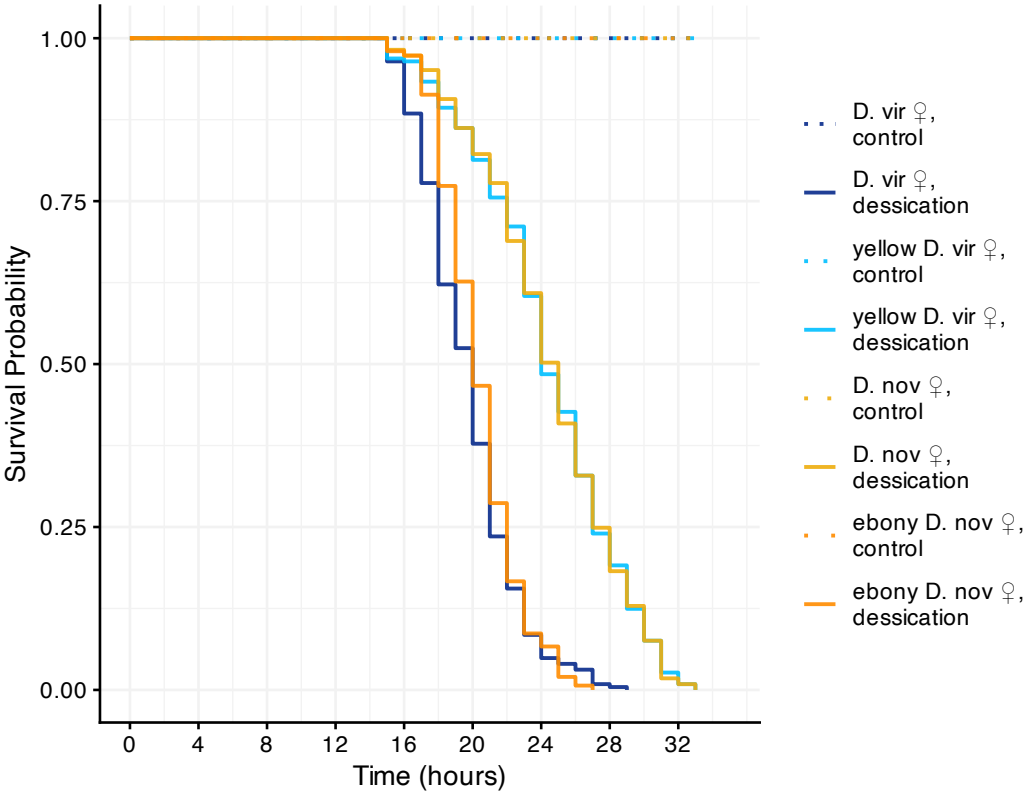
Kaplan-Meier survival curves for female desiccation stress resistance. Desiccation resistance depends on body color rather than species: *ebony D. novamexicana* females survive like WT *D. virilis* females (p_adj_ = 0.23), and *yellow D. virilis* females survive like WT *D. novamexicana* females (p_adj_ = 0.97) (pairwise log-rank tests, Benjamini-Hochberg). All other pairwise comparisons were significant (p_adj_ *<* 2 *×* 10^−16^). Curves are colored by strain and patterned by treatment. Survival differed significantly among strains (log-rank test: *χ*^2^ = 322, df = 3, p = 2.200 × 10^−69^). Each curve represents 75 females per replicate (15 vials of 5 flies) across 3 replicates (except for ebony D. novamexicana, which is limited to 2 replicates). No control flies die in any replicate.

## Discussion

To infer broad general trends about the evolutionary forces and genetics underlying prezygotic barriers, we require a robust foundation of empirical studies across diverse taxa. *Drosophila* has been incredibly powerful for studying the genetics of speciation (Castillo and Barbash 2017), however, our understanding of the specific mechanisms and genetics underlying behavioral isolation remains incomplete. Here, we characterize the genetics and proximate mechanisms of behavioral isolation between *D. virilis* and *D. novamexicana*, which provides further insight into the evolution of reproductive barriers.

Fisher’s theory of sexual selection predicts that a trait-preference system can evolve due to physical linkage between the genetic loci for both (Fisher 1930). Further theoretical work has demonstrated the potential for the evolution of trait-preference systems through a genetic correlation between the sexes (Lande 1981; Kirkpatrick 1982). Here, we find that the major-effect locus underpinning male mate discrimination maps to the X chromosome as Nickel and Civetta (2009) have shown previously. McNabney (2013) used QTL mapping to place the major female CHC QTL within a large inversion on the X chromosome. Therefore, both the male mate discrimination and the female CHC trait map to the X chromosome. The male locus has been mapped only at the resolution of the whole chromosome, so co-localization on the X does not establish tight physical linkage, and it is not known whether the male locus lies within the same inversion complex as the female QTL. It is thus tempting to conclude that localization to the same chromosome confirms the presence of the genetic coupling theorized to be a catalyst for the evolution of behavioral isolation.

(Z)-9-tricosene was highly abundant on *D. novamexicana* females but virtually absent from *D. virilis* females, and adding it to *D. virilis* females reduced mating by *D. virilis* males from 92% to 28%. Consistent with this, (Z)-9-tricosene was low both on F1 hybrid females, which *D. virilis* males do not discriminate against (McNabney 2013), and on *D. novamexicana* females after perfuming-by-crowding, where mating is restored. Neither perfuming treatment fully reproduced the discrimination observed against unmanipulated *D. novamexicana* females. GC-MS showed that perfuming transferred variable amounts of (Z)-9-tricosene: the 10 and 50 µg treatments produced moderate levels, and only the 100 µg treatment approached the natural abundance on *D. novamexicana* females, with high variance among replicates. Inconsistent transfer may therefore explain part of this shortfall, but other compounds may also contribute, either through inhibitory compounds on *D. novamexicana* females or stimulatory compounds absent from them. Our experiments show that (Z)-9-tricosene is sufficient to reduce mating when added to conspecific females. Within the *D. virilis* subgroup, *D. lummei* and *D. americana* females also carry high levels of (Z)-9-tricosene (Liimatainen and Jallon 2007; Davis *et al*. 2021). *D. virilis* males also discriminate against females of these species (Stalker 1942; Nickel and Civetta 2009). A single inhibitory cue could therefore account for male discrimination by *D. virilis* males across the phylad, not just in this one species pair.

Removing the foreleg tarsi restored mating with *D. novamexicana* females to *∼*70%, compared to *∼*87% with conspecific females. Because mating with conspecific females remained high, amputation only slightly impaired courtship in general, and the result indicates that inhibitory input from tarsal contact chemoreceptors is required for discrimination. In *D. simulans*, rejection of *D. melanogaster* females similarly depends on foreleg gustatory neurons that detect female pheromones, and requires *ppk23* and *Gr32a* (Fan *et al*. 2013). In that system, the species difference in response arises in central neurons that process the same sensory input (Seeholzer *et al*. 2018), so divergence in mate discrimination need not involve changes in the receptors themselves. Knockout of *ppk23* did not affect mating success or discrimination in *D. virilis*. In *D. melanogaster*, *ppk23* mutants show reduced courtship but are not mating-deficient (Lu *et al*. 2012; Thistle *et al*. 2012; Toda *et al*. 2012), and our 24-hour assay measured mating outcome rather than courtship latency or intensity. Nevertheless, near-complete discrimination persisted in knockout males, indicating that *ppk23* is not required for detection of the aversive cue. Aversive contact pheromones in *D. melanogaster* are also detected through bitter gustatory receptors such as *Gr33a* and *Gr32a* (Moon *et al*. 2009; Wang *et al*. 2011), which provide alternative candidates. Knockout of *CheA7a*, a member of a gene family related to *CheB* genes implicated in pheromone detection (Starostina *et al*. 2009; Pikielny 2010), also had no effect. The remaining differentially expressed X-linked tarsal genes (*Ir7c, Ir7f* and *Obp19b*) are candidates for further functional tests.

In female oenocytes, core CHC biosynthesis genes, including *Cyp4g1, Hacd1, Hnf4* and *FarO*, did not differ in expression between species, whereas four *elongases* and four *desaturase*-family genes did. CHC differences between *Drosophila* species often arise through changes in *desaturase* and *elongase* expression (Dallerac *et al*. 2000; Chertemps *et al*. 2007; Shirangi *et al*. 2009; Chung *et al*. 2014), and in *D. americana* a truncation in the *elongase* CG17821, shared by *D. novamexicana* and some *D. americana* populations, is associated with shorter CHCs and sexual isolation (Davis *et al*. 2021). The higher expression of the CG17821 ortholog LOC6626909 in *D. virilis*, and the very low expression of the CG31523 ortholog in *D. novamexicana*, are consistent with reduced chain elongation in *D. novamexicana*. Higher expression of *bond*, which is required for 7-tricosene synthesis in *D. melanogaster* (Ng *et al*. 2015), and of *Desat1* and *Desat2* in *D. novamexicana* are consistent with increased monoene production, but expression data alone do not identify which enzymes produce (Z)-9-tricosene. Transcript abundance also does not necessarily reflect enzyme activity, and a subset of differentially expressed genes likely reflects differences in adhering fat body between samples. X-linked genes were not over-represented among differentially expressed genes (17.9% vs. 20.5%), and tan was the only differentially expressed X-linked gene in the CHC candidate list. Because most divergent CHC enzymes are autosomal, the X-linked female QTL (McNabney 2013) may act in trans on autosomal enzyme genes, or may correspond to a coding change in an X-linked gene that does not alter its expression.

Survival under desiccation grouped by body color rather than by species: *ebony D. novamexicana* females survived similarly to wild-type *D. virilis* females, and *yellow D. virilis* females survived similarly to wild-type *D. novamexicana* females. Species-specific CHC profiles are therefore not sufficient to explain differences in desiccation resistance among these strains. This contrasts with previous studies that found no effect of pigmentation on desiccation resistance, including after introgression of *D. americana* pigmentation alleles into *D. novamexicana* (Wittkopp *et al*. 2011) and after experimental evolution for pigmentation in *D. melanogaster* (Rajpurohit *et al*. 2016). The *yellow* and *ebony* mutations are large-effect loss-of-function alleles and both can alter CHC composition (Jackson *et al*. 1981; Massey *et al*. 2019; Lamb *et al*. 2020). Our results therefore indicate that the CHC differences between the two species are unlikely to have evolved through selection for desiccation resistance, but do not definitively establish that pigmentation itself determines desiccation resistance. CHCs function in both waterproofing and chemical communication, and divergence in either function can constrain the other (Chung and Carroll 2015). *D. novamexicana* occupies arid habitats and shows higher desiccation resistance than its darkly pigmented close relative *D. americana* (Davis and Moyle 2019), so environmental selection may have shaped other aspects of its physiology but it seems unlikely that it drives changes in the CHC profile.

Together, our results show that *D. virilis* male mate discrimination against *D. novamexicana* females is X-linked, requires tarsal chemosensory receptors, and is triggered at least in part by (Z)-9-tricosene, and that the corresponding female CHC difference is associated with expression changes at specificity-determining steps of CHC biosynthesis.

## Data Availability

The sequence data generated in this project can be accessed on the Sequence Read Archive (accession PRJNA1575238). Processing scripts and analysis code can be accessed on GitHub repository https://github.com/YAB-Lab/virilis-behavioral-isolation.

## Acknowledgments

We thank Zethus Avery for assistance with mating observations, Anne Scuderi for generating RNA-seq libraries from RNA extracted from foreleg tarsi and oenocytes, April Rahe for performing the CRISPR injections used to generate the *ppk23* and *CheA7a* CRISPR mutants, and Andrew Moura, for help constructing the mesh caps used in the desiccation resistance assay. We are also grateful to Patricia Wittkopp for the generous gift of the *D. novamexicana* ebony mutant strain.

## Supporting Information

**Table S1.** Analysis of deviance table (Type III likelihood ratio tests) for a binomial GLM examining the effects of male identity and female treatment on mating success in the reciprocal F1 hybrid and perfuming-by-crowding experiment.

|  | *χ*<sup>2</sup> | **df** | **p value** |  |
|---|---|---|---|---|
| **male identity** | **187.84** | **3** | **1.785 × 10<sup>−40</sup>** | **\*\*\*** |
| **female treatment** | **60.93** | **1** | **5.902 × 10<sup>−15</sup>** | **\*\*\*** |
| **male x female** | **129.51** | **3** | **6.900 × 10<sup>−28</sup>** | **\*\*\*** |

Significance codes: ‘\*\*\*’ <0.001, ‘\*\*’ <0.01, ‘\*’ <0.05, ‘ns’ ≥ 0.05

**Table S2.**
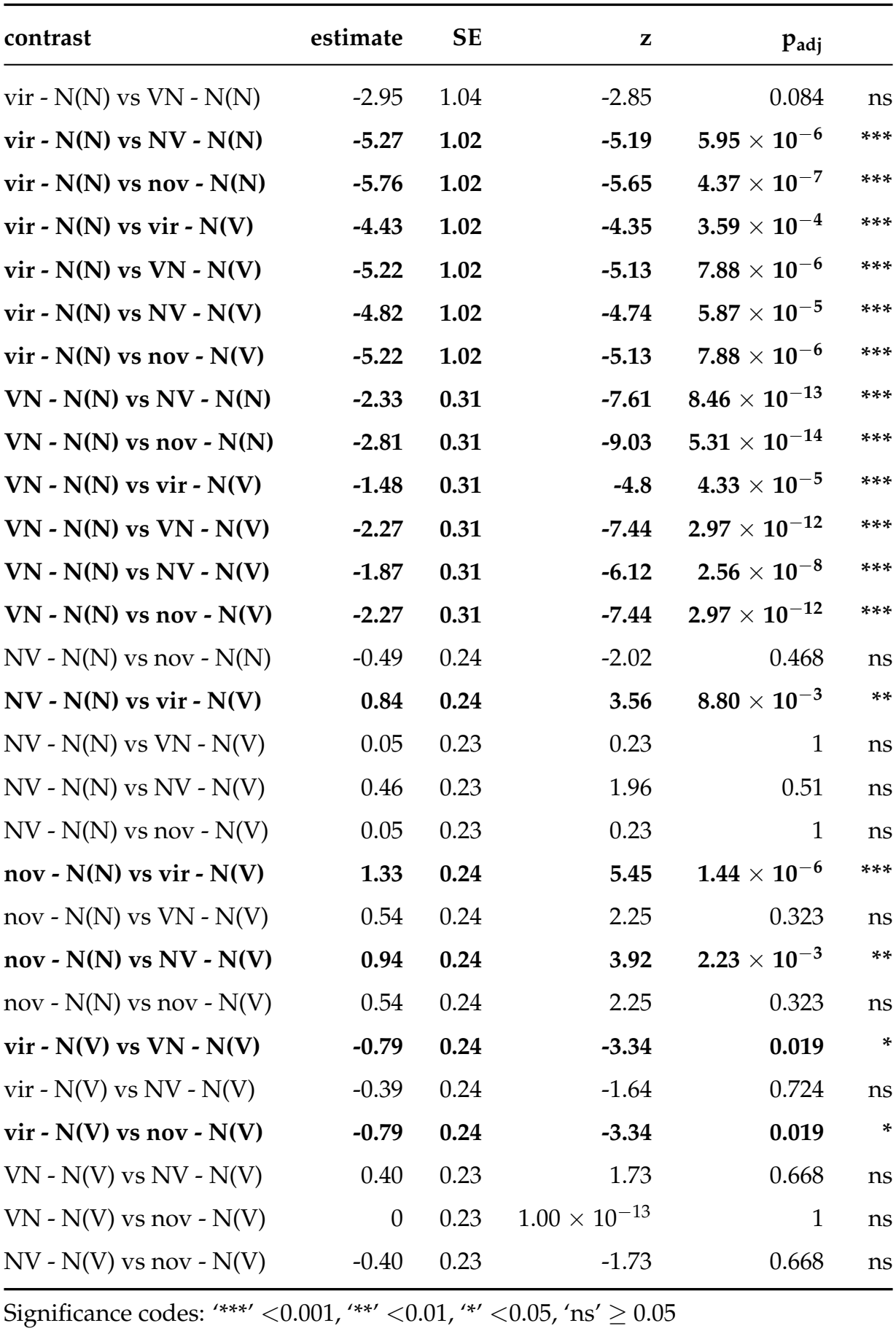
Results of the post hoc pairwise comparisons between groups of male identity x female treatment using Tukey’s HSD for the model in Table S1.

| **contrast** | **estimate** | **SE** | **z** | **p<sub>adj</sub>** |  |
|---|---|---|---|---|---|
| vir - N(N) vs VN - N(N) | -2.95 | 1.04 | -2.85 | 0.084 | ns |
| **vir - N(N) vs NV - N(N)** | **-5.27** | **1.02** | **-5.19** | **5.95 × 10<sup>−6</sup>** | **\*\*\*** |
| **vir - N(N) vs nov - N(N)** | **-5.76** | **1.02** | **-5.65** | **4.37 × 10<sup>−7</sup>** | **\*\*\*** |
| **vir - N(N) vs vir - N(V)** | **-4.43** | **1.02** | **-4.35** | **3.59 × 10<sup>−4</sup>** | **\*\*\*** |
| **vir - N(N) vs VN - N(V)** | **-5.22** | **1.02** | **-5.13** | **7.88 × 10<sup>−6</sup>** | **\*\*\*** |
| **vir - N(N) vs NV - N(V)** | **-4.82** | **1.02** | **-4.74** | **5.87 × 10<sup>−5</sup>** | **\*\*\*** |
| **vir - N(N) vs nov - N(V)** | **-5.22** | **1.02** | **-5.13** | **7.88 × 10<sup>−6</sup>** | **\*\*\*** |
| **VN - N(N) vs NV - N(N)** | **-2.33** | **0.31** | **-7.61** | **8.46 × 10<sup>−13</sup>** | **\*\*\*** |
| **VN - N(N) vs nov - N(N)** | **-2.81** | **0.31** | **-9.03** | **5.31 × 10<sup>−14</sup>** | **\*\*\*** |
| **VN - N(N) vs vir - N(V)** | **-1.48** | **0.31** | **-4.8** | **4.33 × 10<sup>−5</sup>** | **\*\*\*** |
| **VN - N(N) vs VN - N(V)** | **-2.27** | **0.31** | **-7.44** | **2.97 × 10<sup>−12</sup>** | **\*\*\*** |
| **VN - N(N) vs NV - N(V)** | **-1.87** | **0.31** | **-6.12** | **2.56 × 10<sup>−8</sup>** | **\*\*\*** |
| **VN - N(N) vs nov - N(V)** | **-2.27** | **0.31** | **-7.44** | **2.97 × 10<sup>−12</sup>** | **\*\*\*** |
| NV - N(N) vs nov - N(N) | -0.49 | 0.24 | -2.02 | 0.468 | ns |
| **NV - N(N) vs vir - N(V)** | **0.84** | **0.24** | **3.56** | **8.80 × 10<sup>−3</sup>** | **\*\*** |
| NV - N(N) vs VN - N(V) | 0.05 | 0.23 | 0.23 | 1 | ns |
| NV - N(N) vs NV - N(V) | 0.46 | 0.23 | 1.96 | 0.51 | ns |
| NV - N(N) vs nov - N(V) | 0.05 | 0.23 | 0.23 | 1 | ns |
| **nov - N(N) vs vir - N(V)** | **1.33** | **0.24** | **5.45** | **1.44 × 10<sup>−6</sup>** | **\*\*\*** |
| nov - N(N) vs VN - N(V) | 0.54 | 0.24 | 2.25 | 0.323 | ns |
| **nov - N(N) vs NV - N(V)** | **0.94** | **0.24** | **3.92** | **2.23 × 10<sup>−3</sup>** | **\*\*** |
| nov - N(N) vs nov - N(V) | 0.54 | 0.24 | 2.25 | 0.323 | ns |
| **vir - N(V) vs VN - N(V)** | **-0.79** | **0.24** | **-3.34** | **0.019** | **\*** |
| vir - N(V) vs NV - N(V) | -0.39 | 0.24 | -1.64 | 0.724 | ns |
| **vir - N(V) vs nov - N(V)** | **-0.79** | **0.24** | **-3.34** | **0.019** | **\*** |
| VN - N(V) vs NV - N(V) | 0.40 | 0.23 | 1.73 | 0.668 | ns |
| VN - N(V) vs nov - N(V) | 0 | 0.23 | 1.00 × 10<sup>−13</sup> | 1 | ns |
| NV - N(V) vs nov - N(V) | -0.40 | 0.23 | -1.73 | 0.668 | ns |

Significance codes: ‘\*\*\*’ <0.001, ‘\*\*’ <0.01, ‘\*’ <0.05, ‘ns’ ≥ 0.05

**Table S3.** Analysis of deviance table (Type III likelihood ratio tests) for a binomial GLM examining the effects of female identity and male foreleg tarsal status on mating success.

|  | *χ*<sup>2</sup> | **df** | **p value** |  |
|---|---|---|---|---|
| **female identity** | **172.21** | **1** | **2.435 × 10<sup>−39</sup>** | **\*\*\*** |
| tarsal status | 1.7 | 2 | 0.4282 | ns |
| **female x tarsi** | **96.54** | **2** | **1.086 × 10<sup>−21</sup>** | **\*\*\*** |

Significance codes: ‘\*\*\*’ <0.001, ‘\*\*’ <0.01, ‘\*’ <0.05, ‘ns’ ≥ 0.05

**Table S4.** Results of the post hoc pairwise comparisons between groups of female identity x male tarsi status using Fisher’s exact test for the model in Table S3.

| **contrast** | **estimate** | **95% CI** | **p<sub>adj</sub>** |  |
|---|---|---|---|---|
| **nov - intact vs nov - removed** | **23.64** | **[11.06 - 54.96]** | **2.26 × 10<sup>−23</sup>** | **\*\*\*** |
| **nov - intact vs nov - 2-5_rem** | **26.73** | **[12.42 - 62.53]** | **5.39 × 10<sup>−25</sup>** | **\*\*\*** |
| **nov - intact vs vir - intact** | **Inf** | **[252.39 - Inf]** | **1.05 × 10<sup>−54</sup>** | **\*\*\*** |
| **nov - intact vs vir - removed** | **67.16** | **[28.57 - 172.13]** | **7.00 × 10<sup>−37</sup>** | **\*\*\*** |
| **nov - intact vs vir - 2-5_rem** | **85.60** | **[35.19 - 232.79]** | **2.06 × 10<sup>−39</sup>** | **\*\*\*** |
| nov - removed vs nov - 2-5_rem | 1.13 | [0.62 - 2.07] | 0.774 | ns |
| **nov - removed vs vir - intact** | **Inf** | **[12.14 - Inf]** | **7.93 × 10<sup>−12</sup>** | **\*\*\*** |
| **nov - removed vs vir - removed** | **2.87** | **[1.42 - 6.06]** | **2.89 × 10<sup>−3</sup>** | **\*\*** |
| **nov - removed vs vir - 2-5_rem** | **3.69** | **[1.74 - 8.30]** | **4.69 × 10<sup>−4</sup>** | **\*\*\*** |
| **nov - 2-5_rem vs vir - intact** | **Inf** | **[10.69 - Inf]** | **9.16 × 10<sup>−11</sup>** | **\*\*\*** |
| **nov - 2-5_rem vs vir - removed** | **2.54** | **[1.24 - 5.38]** | **0.010** | **\*** |
| **nov - 2-5_rem vs vir - 2-5_rem** | **3.26** | **[1.53 - 7.37]** | **1.82 × 10<sup>−3</sup>** | **\*\*** |
| **vir - intact vs vir - removed** | **0** | **[0 - 0.25]** | **7.18 × 10<sup>−5</sup>** | **\*\*\*** |
| **vir - intact vs vir - 2-5_rem** | **0** | **[0 - 0.34]** | **5.49 × 10<sup>−4</sup>** | **\*\*\*** |
| vir - removed vs vir - 2-5_rem | 1.28 | [0.53 - 3.16] | 0.732 | ns |

Significance codes: ‘\*\*\*’ <0.001, ‘\*\*’ <0.01, ‘\*’ <0.05, ‘ns’ ≥ 0.05

**Table S5.** Ka/Ks ratios for X-linked chemosensory genes between *D. virilis* and *D. novamexicana.*. The ratio of nonsynonymous (Ka) to synonymous (Ks) substitution rates between *D. virilis* and *D. novamexicana* orthologs of chemosensory genes on the X chromosome. Genes expressed in the male foreleg tarsal RNA-seq dataset are shown in bold and highlighted in grey.

| **Gene symbol** | **K<sub>a</sub>/K<sub>s</sub>** |
|---|---|
| ***Obp8a*** | **0.865** |
| ***CheA7a*** | **0.778** |
| *Or2a* | 0.654 |
| *Or10a* | 0.581 |
| *Or19a* | 0.376 |
| *ppk28* | 0.324 |
| *Gr5a* | 0.317 |
| *Ir7d* | 0.314 |
| *Obp19c* | 0.303 |
| *Gr8a* | 0.299 |
| *Or9a* | 0.279 |
| *Or1a* | 0.248 |
| *Ir7b* | 0.241 |
| ***Obp19b*** | **0.203** |
| ***Obp19d*** | **0.197** |
| *Gr10a* | 0.178 |
| *Gr2a* | 0.178 |
| ***Ir7c*** | **0.152** |
| *Ir11a* | 0.148 |
| *Ir7a* | 0.136 |
| ***Obp19a*** | **0.134** |
| ***Ir7f*** | **0.12** |
| ***Ir21a*** | **0.113** |
| ***ppk23*** | **0.109** |
| *Ir8a* | 0.104 |
| *Ir7e* | 0.079 |
| *Ir7g* | 0.062 |
| *iav* | 0.061 |
| *Or92a* | 0.06 |
| *Ir10a* | 0.055 |

**Table S6.**
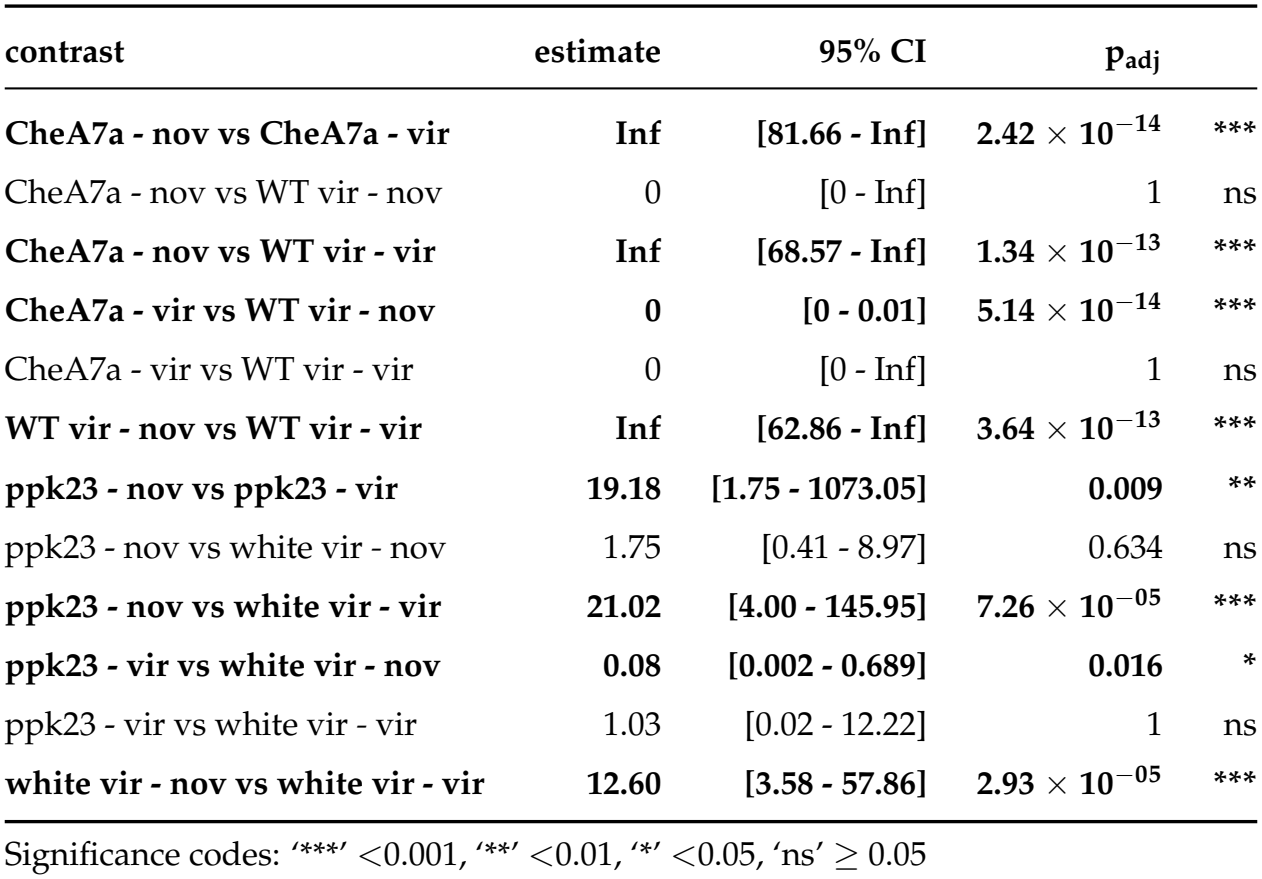
Results of the post hoc pairwise comparisons for the gene knockout strain matings using Fisher’s exact test.

**Table S7.** Analysis of deviance table (Type III likelihood ratio tests) for a binomial GLMM examining the effects of male identity and female Z-9-tricosene perfuming on mating success.

|  | χ<sup>2</sup> | **df** | **p value** |  |  |
|---|---|---|---|---|---|
| **(Intercept)** | **24.6757** | **1** | **6.783 × 10<sup>−07</sup>** | **\*\*\*** | **\*\*\*** |
| **male identity** | **5.9826** | **1** | **0.01445** | **\*** | **\*** |
| **Z9T dose** | **64.1098** | **3** | **7.776 × 10<sup>−14</sup>** | **\*\*\*** | **\*\*\*** |
| **male:Z9T** | **42.7729** | **3** | **2.75 × 10<sup>−09</sup>** | **\*\*\*** | **\*\*\*** |

Significance codes: ‘\*\*\*’ <0.001, ‘\*\*’ <0.01, ‘\*’ <0.05, ‘ns’ ≥ 0.05

**Table S8.**
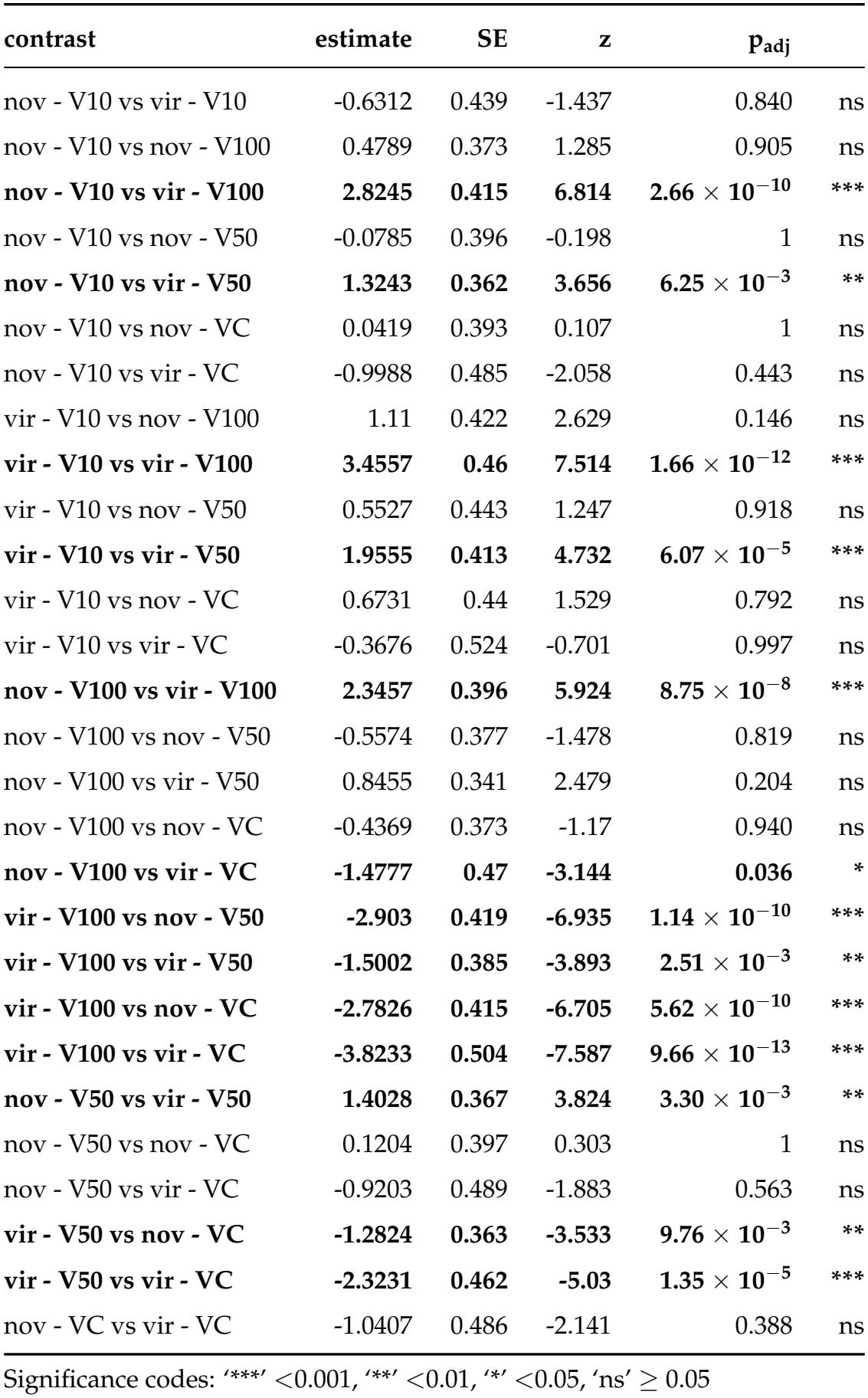
Results of the post hoc pairwise comparisons between groups of male identity x female Z-9-tricosene dose using Tukey’s HSD for the model in Table 6.

| **contrast** | **estimate** | **SE** | **z** | **p<sub>adj</sub>** |  |
|---|---|---|---|---|---|
| nov - V10 vs vir - V10 | -0.6312 | 0.439 | -1.437 | 0.840 | ns |
| nov - V10 vs nov - V100 | 0.4789 | 0.373 | 1.285 | 0.905 | ns |
| **nov - V10 vs vir - V100** | **2.8245** | **0.415** | **6.814** | **2.66 × 10<sup>−10</sup>** | **\*\*\*** |
| nov - V10 vs nov - V50 | -0.0785 | 0.396 | -0.198 | 1 | ns |
| **nov - V10 vs vir - V50** | **1.3243** | **0.362** | **3.656** | **6.25 × 10<sup>−3</sup>** | **\*\*** |
| nov - V10 vs nov - VC | 0.0419 | 0.393 | 0.107 | 1 | ns |
| nov - V10 vs vir - VC | -0.9988 | 0.485 | -2.058 | 0.443 | ns |
| vir - V10 vs nov - V100 | 1.11 | 0.422 | 2.629 | 0.146 | ns |
| **vir - V10 vs vir - V100** | **3.4557** | **0.46** | **7.514** | **1.66 × 10<sup>−12</sup>** | **\*\*\*** |
| vir - V10 vs nov - V50 | 0.5527 | 0.443 | 1.247 | 0.918 | ns |
| **vir - V10 vs vir - V50** | **1.9555** | **0.413** | **4.732** | **6.07 × 10<sup>−5</sup>** | **\*\*\*** |
| vir - V10 vs nov - VC | 0.6731 | 0.44 | 1.529 | 0.792 | ns |
| vir - V10 vs vir - VC | -0.3676 | 0.524 | -0.701 | 0.997 | ns |
| **nov - V100 vs vir - V100** | **2.3457** | **0.396** | **5.924** | **8.75 × 10<sup>−8</sup>** | **\*\*\*** |
| nov - V100 vs nov - V50 | -0.5574 | 0.377 | -1.478 | 0.819 | ns |
| nov - V100 vs vir - V50 | 0.8455 | 0.341 | 2.479 | 0.204 | ns |
| nov - V100 vs nov - VC | -0.4369 | 0.373 | -1.17 | 0.940 | ns |
| **nov - V100 vs vir - VC** | **-1.4777** | **0.47** | **-3.144** | **0.036** | **\*** |
| **vir - V100 vs nov - V50** | **-2.903** | **0.419** | **-6.935** | **1.14 × 10<sup>−10</sup>** | **\*\*\*** |
| **vir - V100 vs vir - V50** | **-1.5002** | **0.385** | **-3.893** | **2.51 × 10<sup>−3</sup>** | **\*\*** |
| **vir - V100 vs nov - VC** | **-2.7826** | **0.415** | **-6.705** | **5.62 × 10<sup>−10</sup>** | **\*\*\*** |
| **vir - V100 vs vir - VC** | **-3.8233** | **0.504** | **-7.587** | **9.66 × 10<sup>−13</sup>** | **\*\*\*** |
| **nov - V50 vs vir - V50** | **1.4028** | **0.367** | **3.824** | **3.30 × 10<sup>−3</sup>** | **\*\*** |
| nov - V50 vs nov - VC | 0.1204 | 0.397 | 0.303 | 1 | ns |
| nov - V50 vs vir - VC | -0.9203 | 0.489 | -1.883 | 0.563 | ns |
| **vir - V50 vs nov - VC** | **-1.2824** | **0.363** | **-3.533** | **9.76 × 10<sup>−3</sup>** | **\*\*** |
| **vir - V50 vs vir - VC** | **-2.3231** | **0.462** | **-5.03** | **1.35 × 10<sup>−5</sup>** | **\*\*\*** |
| nov - VC vs vir - VC | -1.0407 | 0.486 | -2.141 | 0.388 | ns |

Significance codes: ‘\*\*\*’ <0.001, ‘\*\*’ <0.01, ‘\*’ <0.05, ‘ns’ ≥ 0.05

**Table S9.** Candidate CHC-pathway genes tested for differential expression between *D. virilis* and *D. novamexicana* female oenocytes. The 71 *D. virilis* loci on the CHC biosynthesis candidate list that were present in the differential expression results, grouped by priority tier. Tiers are ordered by their prior probability of explaining a species difference in a 23-carbon monoene. Gene, *D. virilis* gene symbol (NCBI LOC identifier where no named symbol is assigned); Gene name, NCBI gene description; Family, enzyme family or functional class; Pathway step, inferred role in CHC biosynthesis, transport or perception, based on the *D. melanogaster* orthologue.

| **Gene** | **Gene name** | **Priority tier** | **Family** | **Pathway step** |
|---|---|---|---|---|
| *Baldspot* | elongation of very long chain fatty acids protein baldspot | 1 – chain-length determination | elongase | Condensation step (ELOVL6-like) |
| *bond* | james bond | 1 – chain-length determination | elongase | Condensation step; very-long-chain elongation |
| *LOC6624815* | very long chain fatty acid elongase AAEL008004 | 1 – chain-length determination | elongase | Condensation step |
| *LOC6626909* | uncharacterized LOC6626909 | 1 – chain-length determination | elongase | Condensation step |
| *LOC6626910* | uncharacterized LOC6626910 | 1 – chain-length determination | elongase | Condensation step |
| *LOC6626911* | very long chain fatty acid elongase F | 1 – chain-length determination | elongase | Condensation step |
| *LOC6630978* | very long chain fatty acid elongase 7 | 1 – chain-length determination | elongase | Condensation step |
| *LOC6630979* | very long chain fatty acid elongase AAEL008004 | 1 – chain-length determination | elongase | Condensation step |
| *LOC6635162* | very long chain fatty acid elongase F | 1 – chain-length determination | elongase | Condensation step |
| *Cyt-b5* | Cytochrome b5 | 2 – desaturase substrate choice | desaturase | Cytochrome b5; electron carrier |
| *Cyt-b5-r* | Cytochrome b5-related | 2 – desaturase substrate choice | desaturase | Cytochrome b5 reductase; electron donor to desaturases |
| *Desat1* | Desaturase 1 | 2 – desaturase substrate choice | desaturase | Acyl-CoA Δ9 desaturase; sets the first double bond |
| *Desat2* | Desaturase 2 | 2 – desaturase substrate choice | desaturase | Acyl-CoA Δ9 desaturase with shifted substrate specificity |
| *ifc* | delta4-sphingolipid-FADS-like protein ifc | 2 – desaturase substrate choice | desaturase | Dihydroceramide desaturase |
| *LOC6627929* | cytochrome b5-related protein | 2 – desaturase substrate choice | desaturase | Acyl-CoA desaturase (uncharacterised) |
| *LOC6632424* | acyl-CoA Δ12-desaturase | 2 – desaturase substrate choice | desaturase | Acyl-CoA desaturase (uncharacterised) |
| *LOC6632428* | acyl-CoA Δ11 desaturase | 2 – desaturase substrate choice | desaturase | Acyl-CoA desaturase (uncharacterised) |
| *LOC6632429* | acyl-CoA Δ9 desaturase | 2 – desaturase substrate choice | desaturase | Acyl-CoA desaturase (uncharacterised) |
| *LOC6632620* | acyl-CoA desaturase | 2 – desaturase substrate choice | desaturase | Acyl-CoA desaturase (uncharacterised) |
| *Hacd1* | 3-hydroxyacyl-CoA dehydratase 1 | 3 – shared-step flux | elongase cycle | 3-hydroxyacyl-CoA dehydratase (HACD), step 3 |
| *spidey* | hydroxysteroid 17-*β* dehydrogenase 12 spidey | 3 – shared-step flux | elongase cycle | 3-ketoacyl-CoA reductase (KAR), step 2 of the elongation cycle |
| *FarO* | Fatty acyl-CoA reductase in oenocytes | 3 – shared-step flux | FAR | Fatty acyl-CoA reductase (oenocyte); acyl-CoA → aldehyde |
| *LOC6625725* | putative fatty acyl-CoA reductase CG5065 | 3 – shared-step flux | FAR | Fatty acyl-CoA reductase |
| *LOC6626084* | putative fatty acyl-CoA reductase CG8306 | 3 – shared-step flux | FAR | Fatty acyl-CoA reductase |
| *LOC6626646* | putative fatty acyl-CoA reductase CG5065 | 3 – shared-step flux | FAR | Fatty acyl-CoA reductase |
| *LOC6629266* | fatty acyl-CoA reductase wat | 3 – shared-step flux | FAR | Fatty acyl-CoA reductase |
| *LOC6630377* | fatty acyl-CoA reductase wat | 3 – shared-step flux | FAR | Fatty acyl-CoA reductase |
| *wat* | waterproof | 3 – shared-step flux | FAR | Fatty acyl-CoA reductase (waterproof) |
| *Acbp1* | Acyl-CoA binding protein 1 | 3 – shared-step flux | FAS/precursor | Acyl-CoA binding protein |
| *AcCoAS* | acetyl coenzyme A synthase | 3 – shared-step flux | FAS/precursor | Acetate → acetyl-CoA |
| *Acsl* | Acyl-CoA synthetase long-chain | 3 – shared-step flux | FAS/precursor | Long-chain acyl-CoA synthetase (activation) |
| *FASN1* | Fatty acid synthase 1 | 3 – shared-step flux | FAS/precursor | De novo C16/C18 straight-chain fatty acid synthesis |
| *FASN2* | Fatty acid synthase 2 | 3 – shared-step flux | FAS/precursor | Microsomal/oenocyte mFAS; methylmalonyl-CoA incorporation |
| *FASN3* | Fatty acid synthase 3 | 3 – shared-step flux | FAS/precursor | Integument-expressed FAS |
| *pdgy* | pudgy | 3 – shared-step flux | FAS/precursor | Acyl-CoA synthetase (pudgy) |
| *Cyp4g1* | Cytochrome P450 4g1 | 3 – shared-step flux | P450 decarbonylase | Oxidative decarbonylation of long-chain aldehyde → C<sub>*n*−1</sub> hydrocarbon + CO<sub>2</sub> |
| *Cyp4g15* | Cytochrome P450 4g15 | 3 – shared-step flux | P450 decarbonylase | CYP4G paralogue |
| *Cpr* | Cytochrome P450 reductase | 3 – shared-step flux | reductase partner | NADPH-cytochrome P450 reductase; electron donor to CYP4G |
| *abd-A* | abdominal A | 4 – regulators | oenocyte development | Hox input to oenocyte induction |
| *salm* | spalt major | 4 – regulators | oenocyte development | Spalt major; oenocyte identity |
| *bur* | GMP synthase burgundy | 4 – regulators | regulator (hormonal) | Bursicon alpha subunit |
| *EcR* | Ecdysone receptor | 4 – regulators | regulator (hormonal) | Ecdysone receptor |
| *Eip75B* | Ecdysone-induced protein 75B | 4 – regulators | regulator (hormonal) | Ecdysone-induced nuclear receptor |
| *gce* | germ cell-expressed bHLH-PAS | 4 – regulators | regulator (hormonal) | Germ-cell-expressed; JH receptor paralogue |
| *Kr-h1* | Kruppel homolog 1 | 4 – regulators | regulator (hormonal) | JH-response transcription factor |
| *Met* | Methoprene-tolerant | 4 – regulators | regulator (hormonal) | Juvenile hormone receptor |
| *rk* | G-protein coupled receptor rickets | 4 – regulators | regulator (hormonal) | Rickets; bursicon receptor |
| *tai* | taiman | 4 – regulators | regulator (hormonal) | Taiman; EcR coactivator |
| *usp* | retinoid X receptor ultraspiracle | 4 – regulators | regulator (hormonal) | Ultraspiracle; EcR heterodimer partner |
| *Hnf4* | Hepatocyte nuclear factor 4 | 4 – regulators | regulator (metabolic) | Nuclear receptor directing oenocyte lipid catabolism/export |
| *chico* | insulin receptor substrate 1 chico | 4 – regulators | regulator (nutritional) | IRS adaptor |
| *foxo* | forkhead box, sub-group O | 4 – regulators | regulator (nutritional) | FOXO transcription factor |
| *InR* | Insulin-like receptor | 4 – regulators | regulator (nutritional) | Insulin receptor in oenocytes |
| *Ddc* | aromatic-L-amino-acid decarboxylase | 4 – regulators | regulator (other) | Dopa decarboxylase; dopamine synthesis |
| *e* | nonribosomal peptide synthetase ebony | 4 – regulators | regulator (other) | Ebony; NBAD synthase |
| *ple* | tyrosine hydroxylase ple | 4 – regulators | regulator (other) | Tyrosine hydroxylase; dopamine synthesis |
| *t* | C45 family peptidase tan | 4 – regulators | regulator (other) | Tan; NBAD hydrolase |
| *dsx* | transcription factor doublesex | 4 – regulators | regulator (sex) | Terminal sex-determination transcription factor |
| *LOC6632808* | sex determination protein fruitless | 4 – regulators | regulator (sex) | Transcription factor; non-sex-specific isoform acts in oenocytes |
| *tra2* | transformer 2 | 4 – regulators | regulator (sex) | Sex-determination splicing cofactor |
| *snu* | ABC-type transporter snustorr | 5 – transport and deposition | cuticle barrier | Snustorr; cuticular envelope / barrier assembly |
| *LOC6634103* | 1-acylglycerol-3-phosphate O-acyltransferase Pnpla3 | 5 – transport and deposition | storage | Brummer lipase; TAG mobilisation |
| *Lsd-1* | lipid storage droplet-1 | 5 – transport and deposition | storage | Perilipin-1; lipid droplet |
| *Lsd-2* | Lipid storage droplet-2 | 5 – transport and deposition | storage | Perilipin-2; lipid droplet |
| *mdy* | diacylglycerol O-acyltransferase | 5 – transport and deposition | storage | Midway; DGAT1 |
| *apolpp* | retinoid- and fatty-acid binding glycoprotein apolipophorin | 5 – transport and deposition | transport | Apolipophorin (Lpp); hemolymph hydrocarbon carrier |
| *Apoltp* | Apolipoprotein lipid transfer particle | 5 – transport and deposition | transport | Lipid transfer particle |
| *LOC116649748* | very low-density lipoprotein receptor-like | 5 – transport and deposition | transport | Lipophorin receptor |
| *Gr39a* | Gustatory receptor 39a | 6 – male perception (not oenocyte-expressed) | perception | Gustatory receptor |
| *Gr66a* | Gustatory receptor 66a | 6 – male perception (not oenocyte-expressed) | perception | Gustatory receptor; bitter neuron marker |
| *ppk25* | pickpocket 25 | 6 – male perception (not oenocyte-expressed) | perception | DEG/ENaC channel subunit |

**Figure S1.**
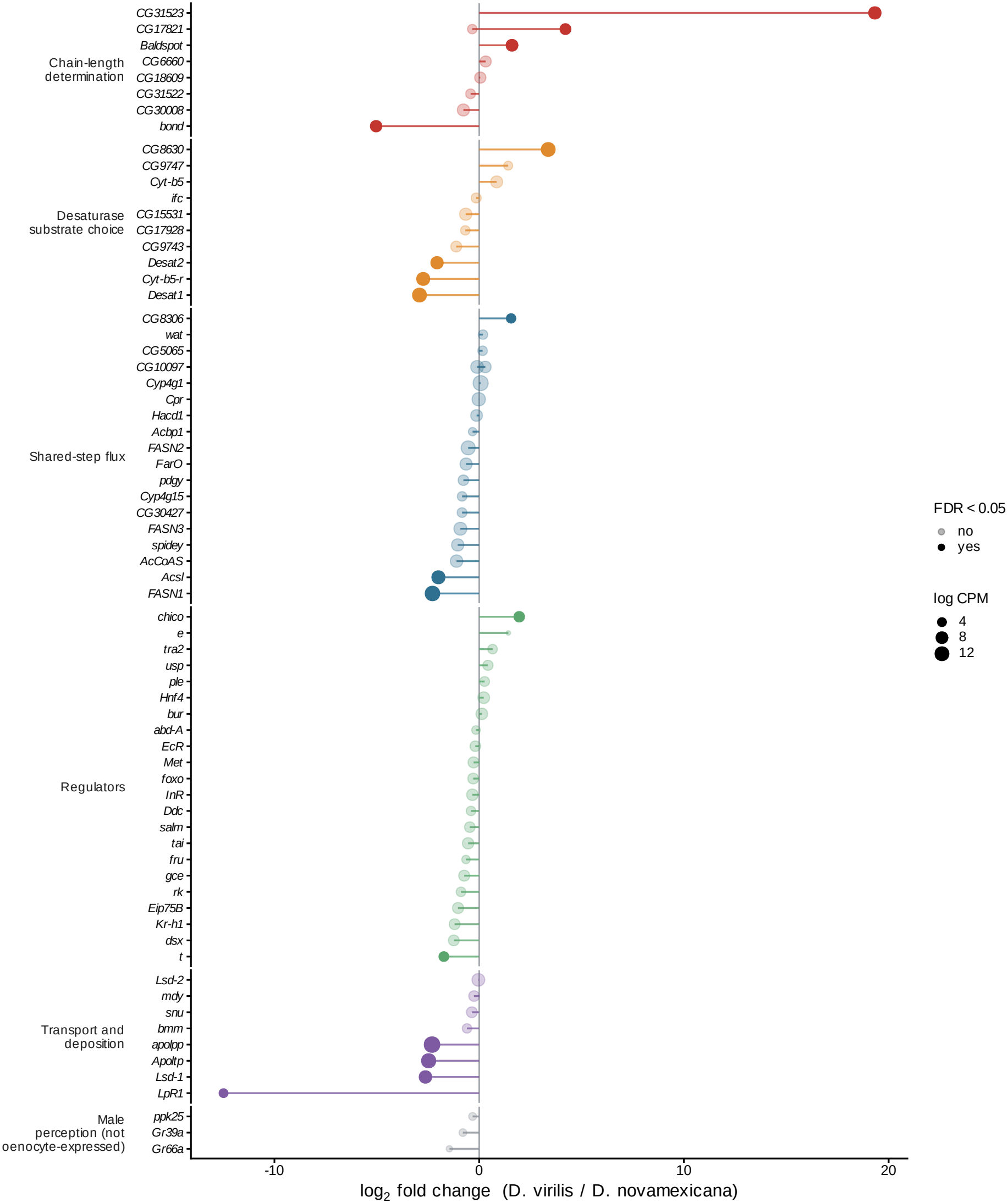
Effect sizes for all 71 loci on the candidate list, grouped by pathway priority tier. Lollipops show log2 fold change; point size is mean expression (logCPM); faded points are not significant at FDR *<* 0.05. Tiers are ordered by their prior probability of explaining a difference in a 23-carbon monoene.

**Figure S2.**
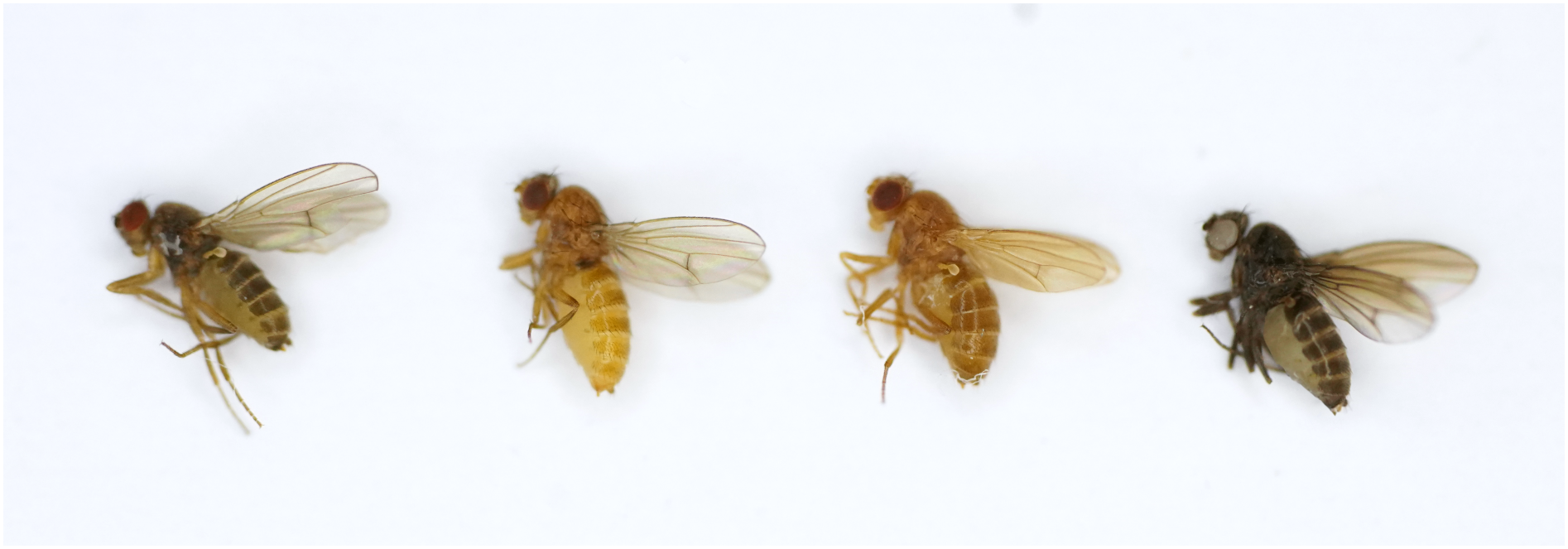
Pigmentation of Drosophila females assayed for desiccation resistance. Representative lateral views of females from left to right: wild-type *D. virilis*, wild-type *D. novamexicana*, yellow *D. virilis* mutant, and ebony *D. novamexicana* mutant.

**Figure S3.**
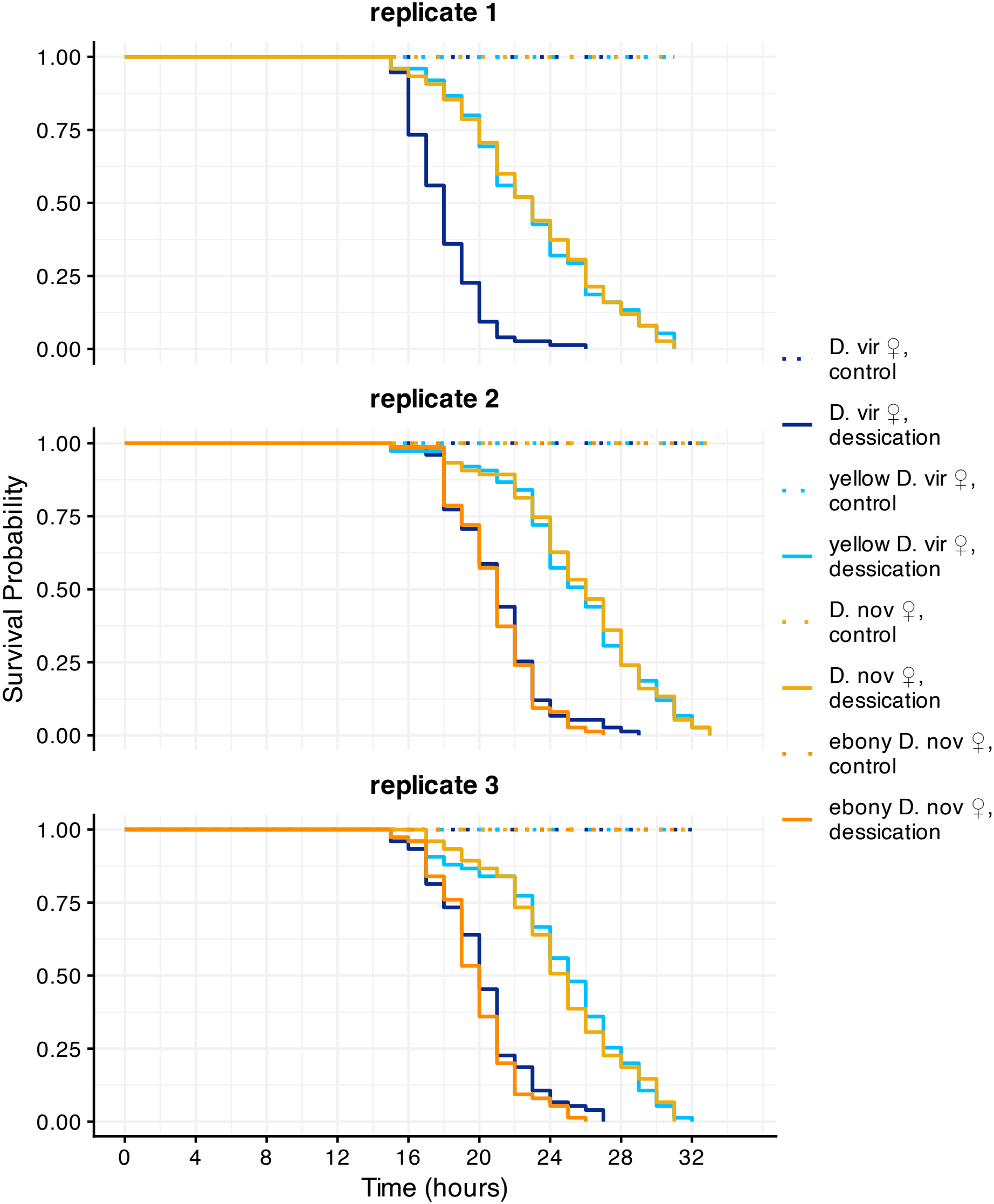
Kaplan-Meier survival curves for female desiccation stress resistance split by replicate. Replicate 1 did not include the *ebony D. novamexicana* strain. All replicates show similar patterns of survival for the strains.

